# Read-level sequence representations retain sample information in sparse metagenomes

**DOI:** 10.64898/2026.11.30.770276

**Authors:** Qing Dai, Joshua Granek, Claudia Gunsch, Pixu Shi, Li Ma

## Abstract

Metagenomic analysis typically treats reference-based profiling as a necessary first step, although profiles become unreliable when reads are scarce and exclude reads without a reference match. We show that read-level features contain predictive information that profiling methods do not capture, particularly when data are sparse. Using Oxford Nanopore Technologies (ONT) metagenomes from five environments, we compared taxonomic profiles with read-level features for predicting environmental origin. Read-level features, Evo2 DNA language model embeddings and tetranucleotide frequencies (TNF), were aggregated to the sample level using several strategies. Evaluated on BioProjects held out from training, read-level models matched taxonomic models with 2,000 4-kb fragments per sample. At lower depths, read-level models outperformed taxonomic models both with or without model retraning on fewer fragments. In the latter setting, with five fragments per sample, Evo2 with attention-based aggregation retained a macro-F1 of 0.68 to 0.74, whereas taxonomic models fell to 0.07 to 0.49. Simple averaging of read features matched attention performance at low depth but plateaued as depth increased, suggesting that aggregation is more important at higher depths. Read-level features also distinguished environments among fragments assigned to the same taxon. Splitting fragments into shorter segments reduced Evo2 but not TNF performance, indicating that the language model uses contiguous sequence context. The low-depth advantage held when ONT-trained models were applied to PacBio metagenomes without retraining. These findings support direct read representation for low-depth and reference-limited metagenomic applications.

## 1 Introduction

Shotgun metagenomics characterizes mixed microbial communities by sequencing DNA directly from samples without cultivation or targeted amplification. A common analytical strategy is to first map sequencing reads against reference databases and summarize them as taxonomic, gene-family, or pathway abundance profiles [1–3]. These profiles are interpretable and have been widely used for community characterization and sample-level prediction [4, 5]. However, reads without reference assignments are typically excluded from downstream analysis [6], and reads assigned to the same taxonomic label are treated as equivalent despite differences in their underlying genomic content [7, 8].

Long-read sequencing makes it possible to extract more information from each individual read. Kilobase-scale reads can span complete coding regions and local genomic neighborhoods [9–11], covering context that short reads rarely capture. This information is largely set aside when reads are summarized into taxonomic or functional assignments, and it can be especially useful at low sequencing depth, where abundance profiles cannot be estimated reliably.

By bypassing reference-based assignment, representing each read directly by sequence features offers a way to use information beyond taxonomic or functional labels. Such read-level features range from simple measures of sequence composition, such as tetranucleotide frequencies (TNF) [12], to embeddings learned by pretrained DNA language models [13–16]. Recent studies have used DNA language model embeddings to distinguish species [17] and predict phenotype from metagenomic data [18]. These studies suggest that read-level features can support the prediction of sample-level properties. Despite this progress, several questions remain unanswered. First, it is not known whether these features carry information beyond taxonomic identity. Second, read-level methods may need less data than profiling method because they can use reads without reference matches. However, their accuracy at low sequencing depth has not been examined. Third, it is unclear whether read-level prediction models trained on one sequencing platform generalize to data from another.

To predict a sample property, individual read representations must be aggregated into a sample-level representation. Clustering of k-mer-based read signatures has been used to predict the geographic origin of shotgun metagenomic samples [19]. Read2Pheno compared averaging with clustering-based summaries of read embeddings for phenotype prediction from 16S data [20]. Other approaches, including SetBERT and abundance-aware set transformers, use attention to construct sample representations from sequence embeddings [21, 22]. MetagenBERT clustered DNA foundation model embeddings of shotgun reads and used cluster frequencies to represent samples for disease classification [18]. These approaches differ in both the sequence features they use and the aggregation methods. However, since representation and aggregation have usually been developed together, their separate contributions remain unclear, particularly at low sequencing depth, where how much information each read carries may matter more than how the reads are combined.

Here, we used the environmental origin of a sample as a test case for predicting sample properties directly from read representations. Using Oxford Nanopore Technologies (ONT) metagenomes from five environments, we compared models built on taxonomic profiles, Evo2 DNA language model embeddings, or TNF features, and examined how aggregation strategy affected prediction, evaluating all models on BioProjects held out from training. To determine how few reads are needed for accurate prediction, we subsampled reads per sample either during training and testing or only at test time. We also tested whether reads assigned to the same taxon still distinguish environments, and how prediction depends on the length of contiguous sequence in each read. Finally, we applied the ONT-trained models without retraining to an independent PacBio panel to assess generalization across sequencing platforms. These analyses show that sample properties can be predicted directly from a small number of long reads, and delineate how representation, aggregation and sequence length contribute to this prediction.

## 2 Results

### 2.1 Read-level models match taxonomic models at full depth and lead at low depth

We first asked whether the environmental origin of a sample can be predicted from representations of its individual reads, and how such predictions compare with those from taxonomic profiles as the number of reads per sample decreases. The dataset comprised 150 BioSamples from 40 BioProjects (Methods, Section 4.1). Each sample was represented by 2,000 fragments, taken as the first 4 kb of reads at least 4 kb long. All models were evaluated on BioProjects held out from training, and performance was measured by macro-F1, the F1 score averaged across the five environments. For read-level models, each fragment was embedded with Evo2 [16], and sample-level predictions were made in four ways. Attention-based multiple-instance learning (ABMIL) [23] predicts from a weighted average of fragment embeddings, with the weights, called attention, learned jointly with the classifier. The other three methods summarize each sample by the proportions of its fragments in groups of similar sequences and pass these to a separate classifier: Gaussian mixture model (GMM) soft assignment [24] with a regularized linear classifier, K-means clustering with XGBoost [25], and K-means clustering with latent Dirichlet allocation (LDA) [26] and logistic regression. For taxonomic models, fragments were classified with Kraken2 [27] and summarized as family-, genus- or species-level abundance profiles, which were used as input to elastic-net logistic regression [28], XGBoost or ABMIL. Model details are given in Methods, Sections 4.3 and 4.4.

At 2,000 fragments per sample, both taxonomic and read-level models predicted environmental origin accurately (Table 1). The strongest taxonomic and read-level models, species-level elastic net and Evo2 ABMIL averaged over ten random seeds, performed equally well, with GMM soft assignment close behind. Both K-means approaches performed worse, possibly because assigning each fragment to a single cluster discards information that soft assignment and attention retain. As the strongest read-level model, Evo2 ABMIL is the focus of the analyses below.

**Table 1.** Core prediction performance.

| **Method** | **Pooled macro-F1** | **Fold macro-F1** | **Fold macro-precision** | **Fold accuracy** |
|---|---|---|---|---|
| **Taxonomic representations** |  |  |  |  |
| Family XGBoost | 0.91 | 0.90 ± 0.020 | 0.93 ± 0.01 | 0.91 ± 0.02 |
| Species elastic net | 0.97 | 0.97 ± 0.010 | 0.98 ± 0.01 | 0.97 ± 0.01 |
| Genus ABMIL (3 seeds) | 0.91 | 0.91 ± 0.04 | 0.92 ± 0.03 | 0.91 ± 0.03 |
| **Read-level representations (Evo2)** |  |  |  |  |
| ABMIL (3 seeds) | 0.93 | 0.92 ± 0.04 | 0.96 ± 0.02 | 0.93 ± 0.04 |
| ABMIL (10 seeds) | 0.97 | 0.96 ± 0.040 | 0.98 ± 0.02 | 0.97 ± 0.03 |
| GMM soft assignment | 0.93 | 0.92 ± 0.04 | 0.92 ± 0.05 | 0.93 ± 0.04 |
| K-means + XGBoost | 0.74 | 0.72 ± 0.04 | 0.74 ± 0.05 | 0.74 ± 0.03 |
| K-means + LDA<sup>1</sup> | 0.72 | 0.71 ± 0.06 | 0.75 ± 0.05 | 0.72 ± 0.06 |

Fold columns report mean ± SE across six test folds.
ABMIL (3 or 10 seeds) averages the predictions of three or ten models trained with different random seeds.
<sup>1</sup> For K-means + LDA, the first metric column is the mean of nine separately calculated pooled macro-F1 scores, and fold summaries likewise average protocol replications.

We next asked how performance changes when fewer fragments are available for both training and prediction. At each reduced depth, all methods received the same random subset of fragments, and model selection and training were repeated (Fig. 1A). At 50 fragments per sample or fewer, Evo2 ABMIL consistently outperformed the best-performing rank for each taxonomic classifier, namely family-level XGBoost, species-level elastic net and genus-level ABMIL. Read-level models are therefore particularly useful when only a few sequences per sample are available.

**Fig. 1.**
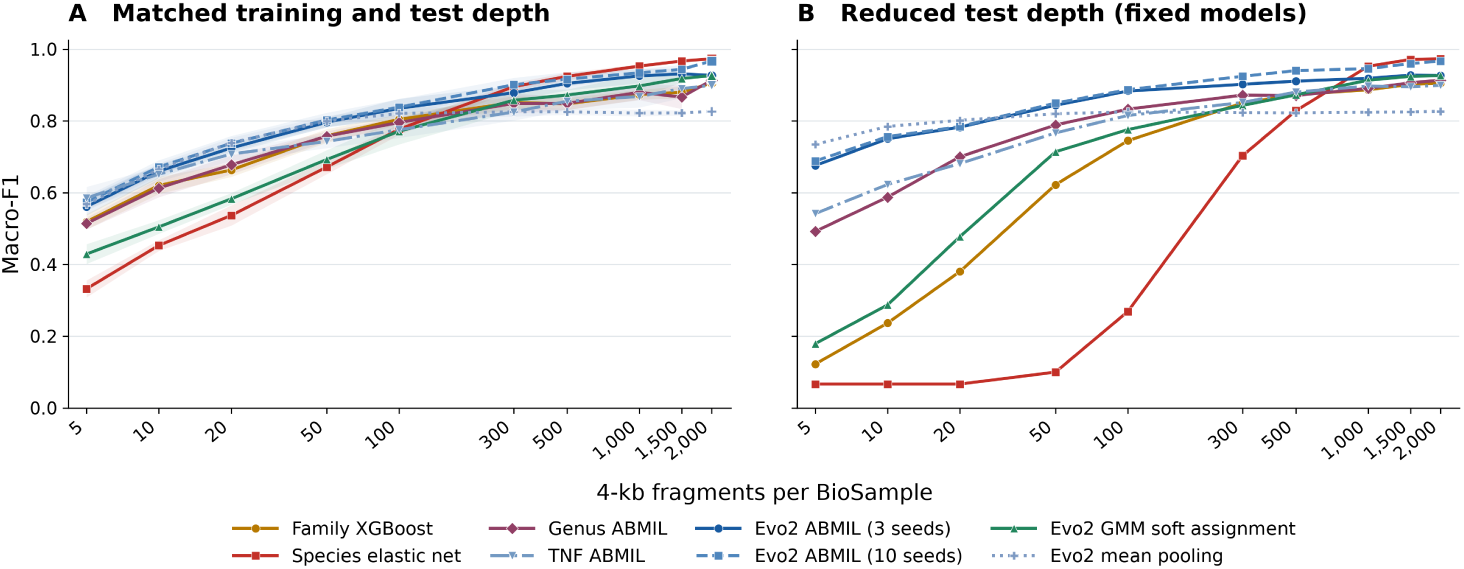
Predicting environment origin at different read depths. At each depth below 2,000 fragments, selection and training are repeated for ten training subsets. A. Prediction after depth-matched retraining. All methods use identical read subsets and splits. Lines average the ten trained-model means, and shading shows their SD. Component ablations inherit the depth-selected Evo2 architecture and training schedule. B. Prediction at reduced test-time read depths.

In practice, a model may be trained on deeply sequenced samples and then applied to samples with few reads. To mimic this setting, we kept the models trained on 2,000 fragments per sample fixed and reduced only the number of fragments in each test sample (Fig. 1B). Here, the advantage of Evo2 ABMIL was larger. The three taxonomic models matched Evo2 ABMIL when test samples contained many fragments but declined sharply at 100 fragments per sample or fewer, whereas Evo2 ABMIL maintained substantially higher macro-F1 even with five fragments per sample. A likely explanation is that a taxonomic profile estimated from a few fragments contains mostly zeros and differs markedly from the profiles seen during training, whereas individual fragment embeddings and their weighted average remain informative. Thus, Evo2 ABMIL retained its advantage at low depth without needing to be retrained on fewer fragments.

To identify the source of the advantage of Evo2 ABMIL, we compared it with two variants (Methods, Section 4.3). In TNF ABMIL, Evo2 embeddings were replaced by TNF features. In Evo2 mean pooling, attention was replaced by a simple average. The same two patterns appeared whether models were retrained at each depth or tested at reduced depth (Figs. 1A and 1B). First, Evo2 ABMIL outperformed TNF ABMIL at most depths, indicating that Evo2 embeddings capture environmental information beyond sequence composition. Second, mean pooling performed similarly to attention up to 50 fragments per sample but stopped improving at larger depths, whereas Evo2 ABMIL continued to improve. Thus, the advantage of Evo2 ABMIL at low depth comes mainly from the information carried by each fragment, while attention adds further benefit as depth increases.

### 2.2 Reads assigned to the same taxon can still distinguish environments

The previous section showed that the advantage of read-level models comes mainly from the information carried by each fragment. We next asked whether this information extends beyond taxonomic assignment. To test this, we selected fragments that Kraken2 assigned to the same taxon in samples from different environments, and trained classifiers to predict the environment of each fragment from its Evo2 embedding or TNF features. Nine taxonomic groups met the inclusion criteria, comprising two families, four genera and three species (Supplementary Table S12). As in the previous analyses, BioProjects used for testing were held out from training (Methods, Section 4.6). Performance was measured by balanced accuracy, the average recall across environments. Because each group occurred in a different number of environments *K*, we report each classifier’s improvement over the chance level of 1*/K*, and we assessed significance by permuting environment labels among BioProjects.

Both Evo2 embeddings and TNF features distinguished environments within the same taxon better than chance (Fig. 2A). Evo2 classifiers exceeded chance in all nine taxonomic groups, with an average gain in balanced accuracy of 14.7 percentage points, and TNF classifiers exceeded chance in eight of the nine, with an average gain of 14.5 percentage points. For both feature types, the average gain and the number of taxonomic groups in which the classifier exceeded chance were significantly higher than under permuted labels (one-sided P values for average gain: Evo2, 0.0022; TNF, 0.0002; one-sided P values for number of groups: Evo2, 0.0174; TNF, 0.0216; Fig. 2B,C). These results show that fragments assigned to the same taxon carry environmental information that taxonomic profiles discard. Because TNF features performed about as well as Evo2 embeddings, much of this information is reflected in simple sequence composition.

**Fig. 2.**
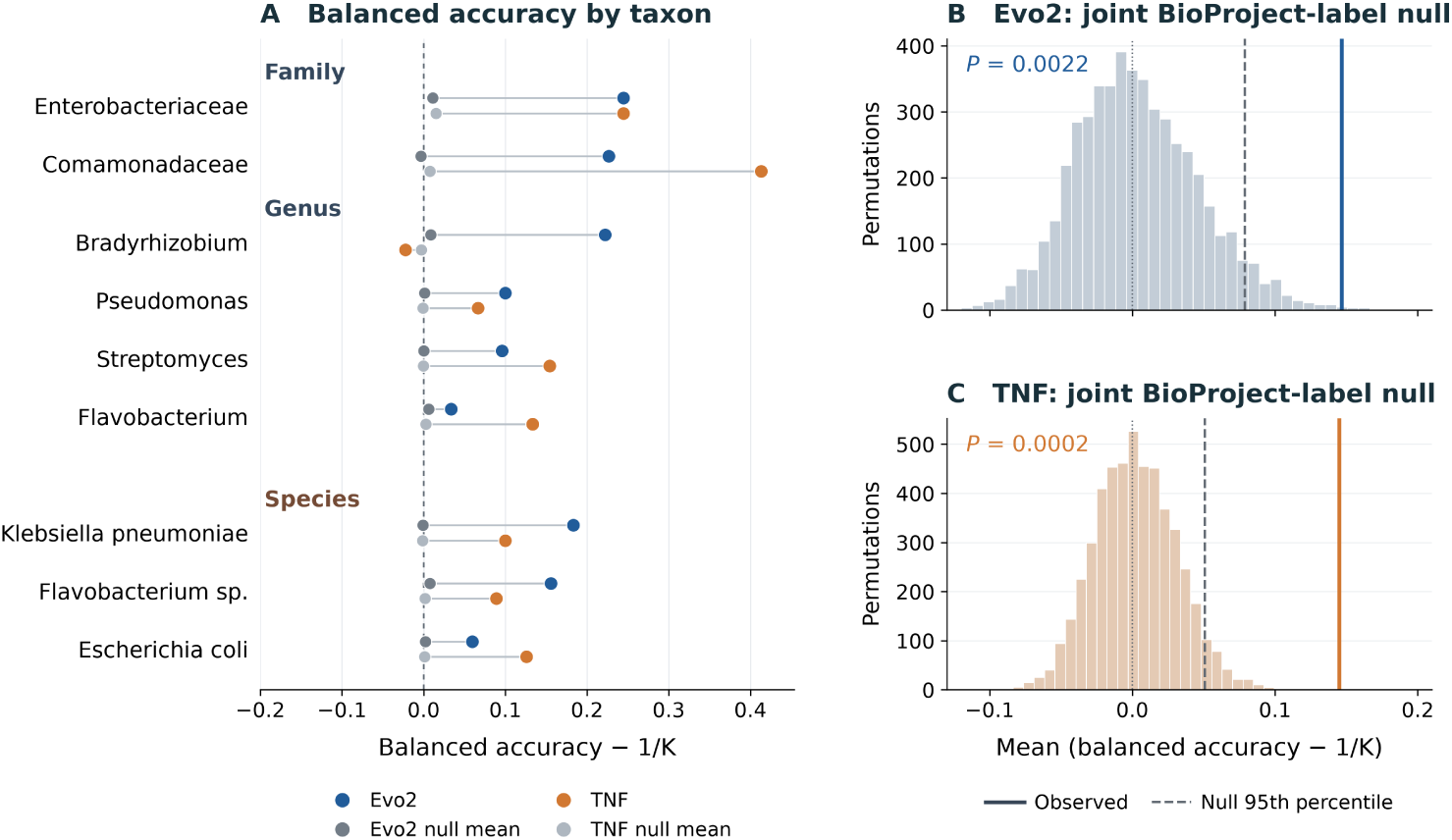
Residual information within taxonomic groups. A, Evo2 and TNF accuracy improvement over chance (1/K); gray points show permutation-null means. B,C, Equal-group mean improvements under 5,000 BioProject-label permutations. Solid lines mark observed values and dashed lines mark the null 95th percentiles.

### 2.3 Contiguous sequence length affects read-level prediction

We then asked whether the information captured by Evo2 depends on the length of contiguous sequence it receives. We split each 4-kb fragment into non-overlapping segments of 250 bp, 1 kb or 2 kb, and kept the intact 4-kb fragments as the reference (Fig. 3A). Segment representations were averaged within each sample and classified with logistic regression (Methods, Section 4.7). Because every condition used the same DNA, differences in performance reflect how the sequence was divided. We applied this design to both Evo2 embeddings and TNF features. Evo2 is designed to use long-range sequence context, whereas TNF depends only on counts of four-base words, which change very little when a fragment is split. TNF therefore serves as a control for the splitting and averaging procedure.

**Fig. 3.**
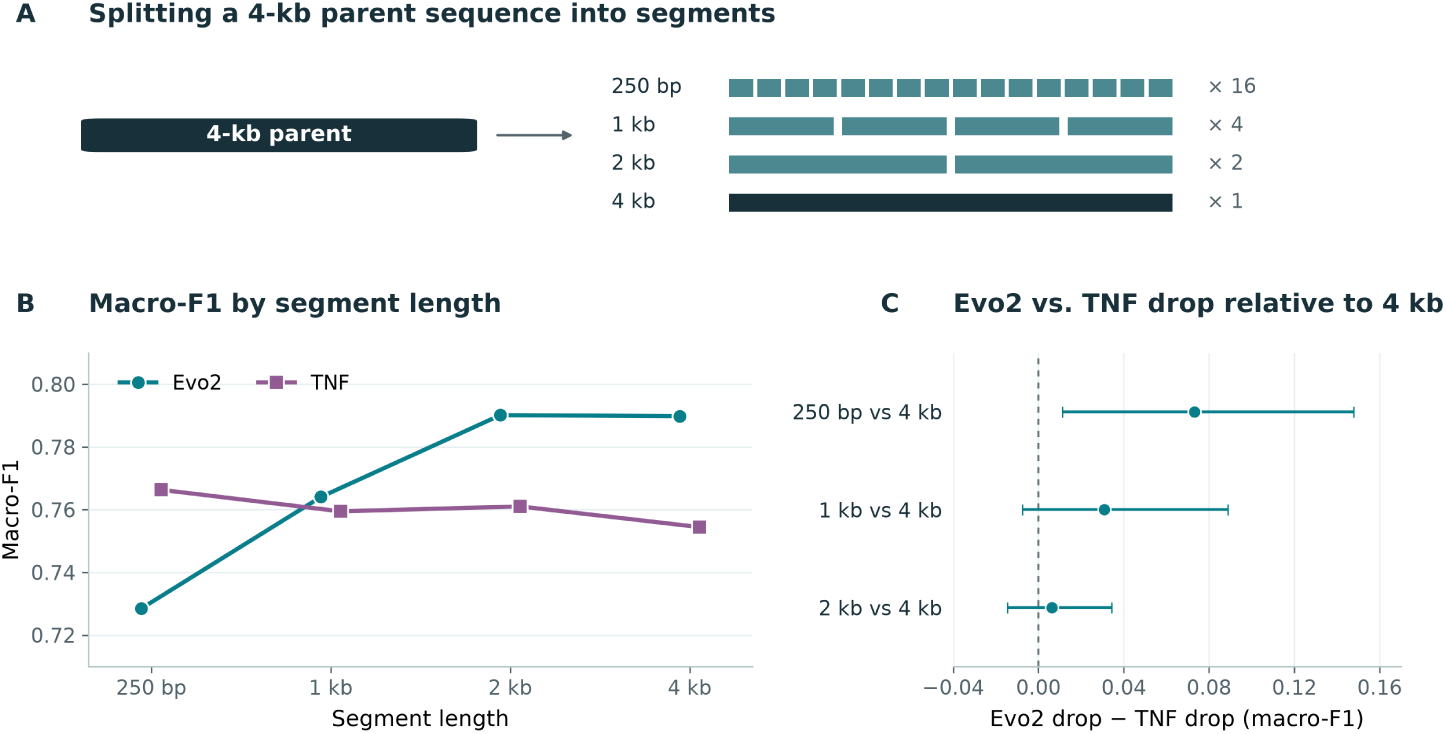
Contiguous sequence length affects read-level prediction. **(A)** Matched-base fragmentation design. The same 4-kb parent sequences were divided into 250-bp, 1-kb, or 2-kb segments. **(B)** Pooled out-of-fold macro-F1 across segment lengths using Evo2 embedding and TNF representations. **(C)** Difference between Evo2 and TNF in the macro-F1 drop relative to 4 kb. Positive values indicate a larger drop for Evo2.

Splitting fragments reduced the performance of Evo2 but not that of TNF (Fig. 3B). Evo2 macro-F1 increased with segment length up to 2 kb and changed little between 2 and 4 kb, whereas TNF performance remained nearly constant across lengths. For each segment length, we calculated the drop in macro-F1 relative to intact 4-kb fragments, and compared this drop between Evo2 and TNF. The difference was largest for 250-bp segments (unadjusted two-sided P = 0.04) and smaller for 1-kb and 2-kb segments (Fig. 3C). These results suggest that a long contiguous sequence carries more information than the same sequence split into shorter pieces, and that DNA language models such as Evo2 can exploit this information, whereas sequence composition alone cannot.

### 2.4 The low-depth advantage of read-level models holds across sequencing platforms

Finally, we asked whether read-level models generalize across sequencing platforms. We applied the models trained on ONT data, without retraining, to 133 PacBio samples from 85 BioProjects not used for training (Methods, Sections 4.1 and 4.8). The samples were divided into two panels. The typical panel (48 samples) contained samples that matched common definitions of the five environments, such as human gut or non-polar seawater. The typical panel contained no freshwater samples, so its macro-F1 was averaged over the other four environments. The challenging panel (85 samples) contained samples that carried the same environment labels but were atypical of their environment in host, material, geographic setting or treatment, such as non-human gut or polar seawater. As in Section 2.1, depth was reduced either for both training and testing or only at test time.

When ONT training and PacBio testing used the same depth, read-level models retained their advantage over taxonomic models (Fig. 4A and 4B). In the typical panel, the advantage was clearest at the lowest depth, where Evo2 ABMIL significantly outperformed all three taxonomic models at five fragments per sample after correction for multiple testing (Supplementary Table S17). In the challenging panel, the advantage was smaller but more consistent across depths. Evo2 ABMIL achieved higher mean macro-F1 than every taxonomic model at all depths, and GMM soft assignment did so from 20 fragments per sample onward (Supplementary Table S18). Thus, the low-depth advantage of read-level models observed on ONT data carried over to PacBio data.

**Fig. 4.**
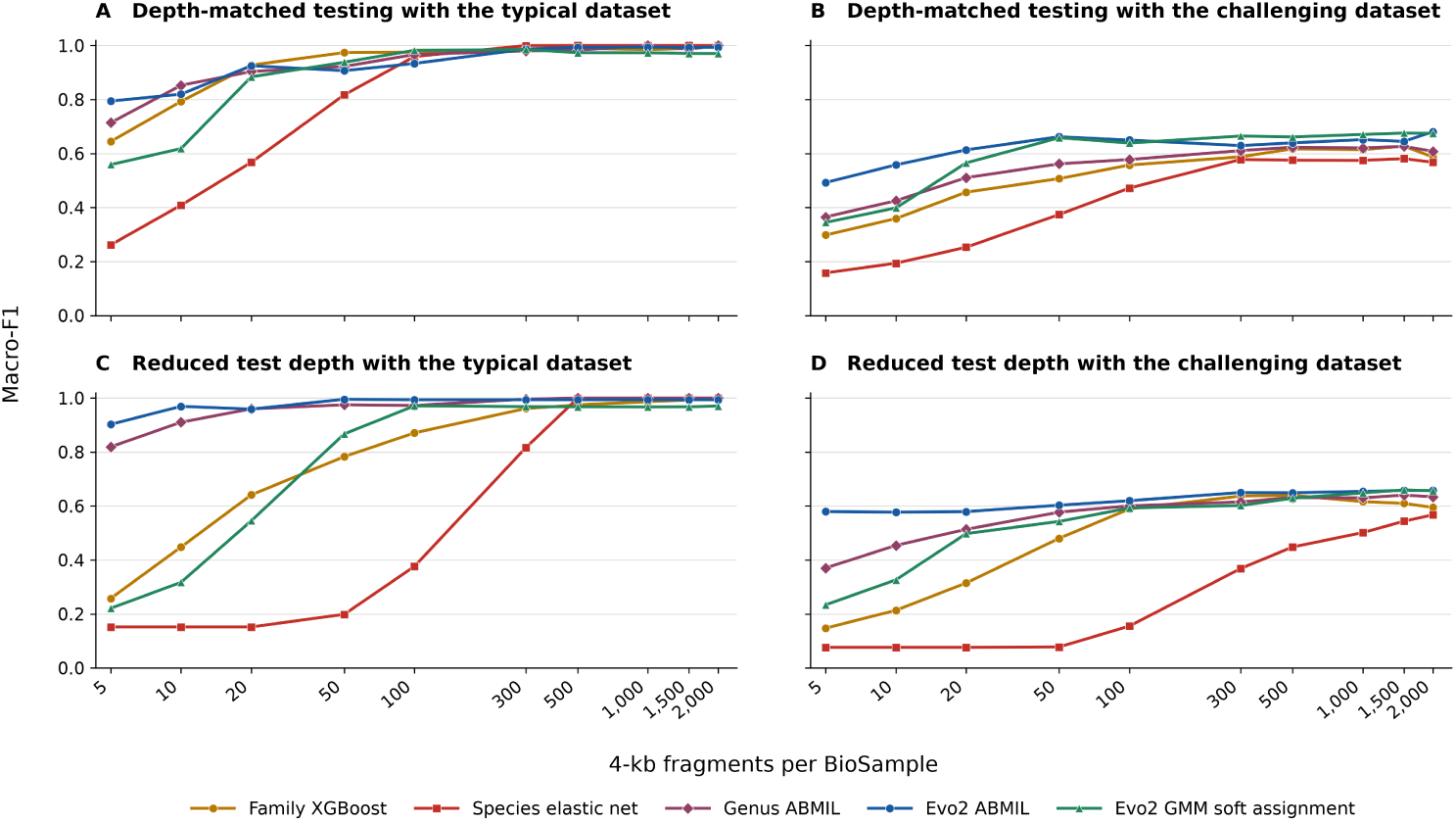
Cross-platform prediction using ONT data training and Pacbio data testing. Lower-depth points average ten training repeats. A.B. Prediction at matched ONT training and PacBio test read budgets. A showed typical Pacbio dataset results, and B showed challenging PacBio dataset results. C.D. Prediction at reduced PacBio test-time read depths using fixed models trained on all 2,000 ONT fragments per sample. C showed PacBio typical dataset results, and D showed PacBio challenging dataset results.

Read-level models also kept their advantage when models trained on 2,000 ONT fragments per sample were tested on fewer PacBio fragments (Fig. 4C and 4D). In the typical panel, all methods predicted nearly perfectly at 2,000 fragments per sample. As depth decreased, family-level XGBoost and species-level elastic net declined sharply and genus-level ABMIL declined less, whereas Evo2 ABMIL retained the highest accuracy at five fragments per sample. Performance was lower overall in the challenging panel, where read-level models were slightly ahead of taxonomic models at 2,000 fragments per sample (Supplementary Table S13). At 50 fragments per sample or fewer, Evo2 ABMIL consistently achieved the highest mean macro-F1, with the taxonomic models falling well behind at five fragments per sample.

The challenging panel also revealed differences between the two read-level aggregation methods (Supplementary Table S14). Evo2 ABMIL correctly classified most polluted-wetland freshwater samples, which neither the taxonomic models nor GMM soft assignment classified correctly. Conversely, GMM soft assignment correctly classified all desert-biocrust soil samples, all of which Evo2 ABMIL misclassified. These contrasting errors suggest that the two methods draw on different information in the same Evo2 embeddings and may be complementary for atypical samples.

## 3 Discussion

Our results show that a small number of metagenomic reads can provide enough information to predict sample-level properties without taxonomic profiling. With ample reads, read-level and taxonomic models performed comparably. With few reads per sample, read-level models were more accurate. This advantage held when models trained on ONT data were applied to PacBio data. Notably, fragments assigned to the same taxon still carried information that distinguished environments, showing that read-level representations capture biological variation that taxonomic profiles do not. These results point to a complementary approach to metagenomic analysis. Conventional methods first summarize sequencing data into predefined taxonomic or functional features. These features may not capture all useful information. In contrast, read-level models can use sequence variation that existing taxonomic or functional annotations may not fully capture. Since different biological questions may depend on different aspects of this variation, read-level models can learn how to use it for different task without prior knowledge of which features will be most informative.

The information found within taxonomic groups is of particular biological interest. Members of the same taxon can differ in accessory genes and genomic organization [7, 8]. Our results suggest that some of this variation is associated with environment. Identifying the fragments and genomic regions that drive these distinctions could reveal environment-specific adaptations below the resolution of taxonomic labels. Such analyses could generate new hypotheses about how microbes adapt to their habitats. The information carried within sequences becomes more valuable when long reads are analyzed with DNA language models. Kilobase-scale fragments can span coding regions and surrounding accessory sequence [10, 11, 29]. Our segment-length analysis showed that Evo2 makes use of this context, whereas sequence composition alone does not. This may help explain why a few long reads can support prediction even when they are too few for detailed community profiling.

Our results also clarify the separate roles of representation and aggregation. When reads were few, mean pooling performed as well as attention. Therefore, the information carried by each read mattered more at low depth, and attention aggregation became beneficial only as more reads were available. ABMIL and GMM soft assignment also made different errors on the same Evo2 embeddings. Each correctly classified atypical sample types that the other missed. Combining attention-based read weighting with the proportions of reads in different sequence groups could improve prediction, particularly for atypical samples.

Accurate prediction from small number of reads could reduce the sequencing effort needed to characterize a sample [30]. Shorter sequencing runs could enable faster turnaround in time-sensitive applications [31], and shallow screening could help select samples for deeper sequencing. Read-level models could also benefit low-biomass samples, where limited sequencing data constrain what can be learned [32]. Similar challenges arise in other sparse molecular data, such as low-coverage single-cell RNA sequencing [33, 34]. Our results suggest that when each observed molecule carries rich sequence information, representing molecules individually can compensate for observing few of them.

This study has several limitations. Our evaluation focused on a single prediction task. Other sample properties, such as host phenotypes, may depend on subtler differences in community composition. We also used Evo2 as a frozen feature extractor. Its pretraining objective does not directly optimize sample-level prediction. Extending read-level models to more phenotypes and to fine-tuned DNA language models will show how broadly this approach applies.

## 4 Methods

### 4.1 Data curation and preprocessing

We evaluated whether sequence features constructed directly from individual reads support sample-level inference compared with taxonomic profiles. The prediction target was the environmental origin of each sample.

We searched the Sequence Read Archive (SRA) for Oxford Nanopore whole-metagenome sequencing data and curated 150 BioSamples: 30 each from freshwater, gut, marine, soil and wastewater, including some less typical sample types, such as stream biofilms and mixed water–sediment samples. Curation balanced the number of samples and source BioProjects across environments, and no BioProject contributed more than five samples, limiting the influence of any single study. We used one SRA run per BioSample. From each run, we took the first 2,000 reads in SRA record order that were at least 4,000 nucleotides long. Each read was truncated to its first 4,000 nucleotides. The resulting 2,000 fragments were used in all taxonomic, embedding, and depth analyses. Search criteria, curation qualifications and sample identities are given in Supplementary Table S1.

We assembled an independent PacBio test panel by screening public NCBI metagenomic datasets, followed by manual review of sample metadata. Samples were divided into typical and challenging groups. Typical sources were defined as human gut, wastewater treatment plant (WWTP) influent, non-polar seawater, typical lake or river freshwater, and ordinary terrestrial soil. Challenging samples carried the same five environment labels but included non-human gut, polar marine water, soils from polar, permafrost or geothermal environments, soils with documented amendments, polluted wetland water, and later wastewater-treatment stages. Selection prioritized project diversity. The final panel contained 48 typical and 85 challenging BioSamples from 85 BioProjects, with no BioSample or BioProject overlap with the ONT core dataset. Counts per environment are given in Supplementary Table S13, and accessions and selection details in Supplementary Table S15. To match the 2,000 fragments per ONT sample, we randomly selected 2,000 reads of at least 4,000 bases without replacement for each PacBio run and sampled a 4-kb window at a random position within each read.

Fragments from both datasets were classified with the same Kraken2 database (Section 4.4) and embedded with the same Evo2 extractor (Section 4.3).

### 4.2 Evaluation design

To ensure that models were always evaluated on studies not seen during training, we used nested cross-validation, where the samples were divided into six folds, each containing five samples from every environment (25 samples), with each BioProject kept within a single fold. In the outer loop, each fold served once as the test set, and the remaining 125 samples formed the development set. Within each development set, the five remaining folds were used in an inner loop, each serving once as the validation set (25 samples) while the other 100 samples were used for training. We selected the model and hyperparameters with the highest mean validation macro-F1 across inner folds, using mean multiclass log loss to break ties. The selected configuration was then refitted on the full development set and evaluated on the test set. All preprocessing steps and models were fitted without access to the corresponding validation or test samples, with one exception: for the K-means XGBoost model, the K-means codebook was fitted once on each development set and reused across its inner folds (Supplementary Table S8). This exception affected model selection only.

Our primary performance measure was macro-F1 across the five environments. Because each sample appears in the test set exactly once, we pooled the test-set predictions from all six outer folds and computed macro-F1 across all 150 samples. Confusion matrices were constructed from the same pooled predictions. We also computed macro-F1, macro-precision and accuracy separately for each outer fold and report their means and standard errors across the six outer folds. Because development sets overlap between outer folds, these standard errors describe variation within this benchmark. Taxonomic models built at different ranks were reported as separate comparisons.

### 4.3 Read-level sequence representations and aggregation

Each fragment was represented in two ways. First, it was embedded with the pretrained Evo2 7B model (evo2_7b) [16], which was kept frozen throughout. We averaged the token representations from layer blocks.20.mlp.l3 to obtain a 4,096-dimensional vector per fragment and L2-normalized it. Second, as a simple sequence-composition baseline, each fragment was represented by its 136 tetranucleotide frequencies (TNF), with reverse complements merged [35].

We compared four methods for aggregating fragment embeddings into sample-level predictions: Evo2 ABMIL, GMM soft assignment, K-means XGBoost and K-means LDA. For Evo2 ABMIL, the instances were fragment embeddings, which were standardized using statistics from the training fragments, optionally reduced by principal component analysis (PCA) fitted on the same fragments, and passed through a learned encoder before standard or gated attention pooling and a prediction head [23]. The architecture and preprocessing were selected by inner cross-validation over multiple random seeds (Supplementary Methods S1.2). We report ensembles of three and ten models that shared this configuration and differed only in random seed, with class probabilities averaged.

For GMM soft assignment, a Gaussian mixture model (GMM) [36] was fitted to the PCA-reduced training-fragment embeddings, and each sample was represented by the posterior probability of each mixture component averaged over its fragments [24]. The classifier was selected from L2-regularized logistic regression, elastic-net logistic regression and shrinkage discriminant analysis [37], and class probabilities were averaged across three GMM seeds. For both K-means methods, K-means clustering of training-fragment embeddings defined a set of codewords, and each fragment was assigned to its nearest codeword. For K-means XGBoost, per-sample codeword frequencies were classified with XGBoost. For K-means LDA, codeword counts were summarized with latent Dirichlet allocation (LDA) [26], and the resulting topic proportions were classified with multinomial logistic regression. K-means LDA was repeated with nine independent fits and the mean score is reported. Search spaces and selected parameters are given in Supplementary Table S2 and Supplementary Tables S6–S9.

We also evaluated two ablations of Evo2 ABMIL that separated the contributions of attention and of the Evo2 representation: 1) Evo2 mean pooling, where attention was replaced with uniform averaging of the encoded fragments; and 2) TNF ABMIL, where Evo2 embeddings were replaced with TNF features, standardized on the training fragments without PCA. All other settings, including the encoder, prediction head, optimizer and number of epochs, were taken from the Evo2 ABMIL configuration selected at the same depth, and both ablations were trained from random initialization.

### 4.4 Taxonomic profile models

Kraken2 version 2.17.1 classified each fragment against the PlusPFP database (k2_pluspfp_20260226) [27]. Clade counts at the family, genus and species ranks formed three separate profiles. Fragments that were unclassified, or assigned only above the modeled rank, were excluded from that rank’s profile.

At each rank, we fitted elastic-net multinomial logistic regression [28], attention-based multiple-instance learning (ABMIL) [23], and XGBoost [25]. Elastic-net regression was run on training-vocabulary counts with a pseudo-count of 0.001, followed by the centered log-ratio (CLR) transformation and training-fitted standardization [38]. ABMIL treats each sample as a bag of instances, each corresponding to a nonzero taxon in the training vocabulary, and learns attention weights to combine them into a sample-level prediction. XGBoost was run on relative abundances, defined as clade counts divided by the number of reads assigned to any taxon at the modeled rank or below. The XGBoost search evaluated two default and 64 random configurations per rank and outer fold. Search spaces and selected hyperparameters are given in Supplementary Methods S1.1 and Supplementary Tables S2–S5. Samples with no fragment assigned at the modeled rank were retained (Supplementary Methods S1.1).

### 4.5 Prediction at reduced depth

To assess how prediction depends on the number of fragments per sample, which we refer to as depth, we evaluated methods at 5, 10, 20, 50, 100, 300, 500, 1,000 and 1,500 fragments per sample in two ways: 1) retraining at reduced depth, in which model selection and training were repeated at each depth and models were tested at the same depth; and 2) reduced test depth, in which the models trained at 2,000 fragments were kept fixed and only the test input was reduced. In both analyses, fragments were drawn at random from each sample’s 2,000 fragments, macro-F1 was calculated for each test draw from the pooled test-set predictions of all 150 samples, and the 2,000-fragment results were obtained from the models in the main analysis evaluated once on all fragments. For each taxonomic classifier, the depth analyses used the rank that performed best at 2,000 fragments per sample: family level for XGBoost, species level for elastic net and genus level for ABMIL (Table 1, Supplementary Table S11).

For retraining at reduced depth, each method’s inner-loop model selection, refitting and outer-fold prediction were rerun using only the drawn fragments, so the selected configuration could differ between depths. Each depth used ten training draws, and all methods were trained on the same fragments in each draw. Each resulting model was evaluated on its own set of ten test draws. Macro-F1 was averaged over the ten test draws for each training draw, and Figure 1A reports the mean and standard deviation over the ten training draws. This analysis included family XGBoost, species elastic net, genus ABMIL, Evo2 ABMIL with three and ten seeds, GMM soft assignment, Evo2 mean pooling and TNF ABMIL. The ten-seed ensemble and the two ablations reused the Evo2 ABMIL configuration selected at each depth rather than repeating selection. K-means XGBoost, and K-means LDA were not retrained at reduced depth. For reduced test depth, all fitted components of the 2,000-fragment models, including standardization, PCA, codebooks and classifiers, were kept fixed. Each depth used ten test draws made without replacement, and all methods received the same fragments in each draw. Figure 1B reports the mean macro-F1 over the ten draws. This analysis included family XGBoost, species elastic net, genus ABMIL, Evo2 ABMIL with three and ten seeds, Evo2 GMM soft assignment, Evo2 mean pooling and TNF ABMIL.

### 4.6 Sequence information within taxonomic groups

To test whether fragments assigned to the same taxon carry information about environment, we trained classifiers within taxonomic groups, each containing fragments that Kraken2 assigned to the same exact taxid across environments. Fragments assigned to descendant taxa were excluded. Groups were included if they supported at least three environments, each with at least three feasible outer BioProject holdouts and two inner validation splits (Supplementary Methods S2). Within each group, every represented environment contributed the same number of fragments. This yielded nine taxonomic groups: two families, four genera and three species.

Within each group, we predicted each fragment’s environment from its Evo2 or TNF features using L2-regularized multinomial logistic regression, with features standardized on the training fragments and the regularization strength selected by balanced accuracy(BA) in the inner folds. All outer and inner splits held out entire BioProjects. For each group, we measured the improvement in BA over chance, 1*/K*, where *K* is the number of environments present in the group, and the primary summary was the mean improvement across the nine groups, with each group weighted equally. Secondary summaries were the normalized improvement, 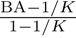, and the number of groups above chance. Macro-F1 was used as a sensitivity metric.

We assessed the mean improvement and the number of groups above chance of both Evo2 and TNF models by randomly permuting environment labels among BioProjects 5,000 times, while preserving the number of BioProjects in each environment. Each BioProject retained the same permuted label across all nine groups. For each permutation, we repeated the full analysis, including fragment selection and nested cross-validation. Only permutations that allowed valid nested BioProject splits in all nine groups were retained. We calculated one-sided P values using an add-one correction. The observed and permuted analyses followed the same eligibility criteria, although the retained environments, selected reads, read budgets, and number of splits could vary between label assignments.

### 4.7 Segment length analysis

We assessed the effect of sequence length using the ONT core dataset (Section 4.1). For each sample, we split the same 2,000 ONT-derived 4-kb sequences (8 Mb in total) into nonoverlapping segments of 250 bp, 1 kb, or 2 kb, keeping the intact 4-kb sequences as a reference. For both Evo2 and TNF, segment representations were averaged within each sample. Mean pooling was used so that differences between segment lengths reflect the representations rather than attention weights. We trained a separate logistic regression classifier for each representation and segment length, evaluating performance by pooled out-of-fold five-class macro-F1.

Uncertainty was estimated by 2,000 paired bootstrap resamples of the 30 environment-by-fold groups. Each group contained five BioSamples from one or more BioProjects. The same resamples were used for all comparisons between representations and segment lengths. Out-of-fold predictions were held fixed, and classifiers were not retrained during bootstrapping. We compared length effects between representations using the difference-in-differences contrast ΔΔ = (*F* 1_Evo2,4 kb_ *− F* 1_Evo2*,L*_) *−* (*F* 1_TNF,4 kb_ *− F* 1_TNF*,L*_), where *L* is the segment length.

### 4.8 Cross-platform evaluation on PacBio metagenomes

We evaluated the ONT-trained models on the PacBio panel (Section 4.1) in two ways, mirroring the ONT depth analyses (Section 4.5). PacBio labels were not used for model fitting or hyperparameter selection, and the typical and challenging panels were evaluated separately.

For depth-matched evaluation, we used five methods: Evo2 ABMIL, Evo2 GMM soft assignment, genus-level taxonomy ABMIL, family-level XGBoost and species-level elastic net. At each depth, we used ONT models trained at the same depth to evaluate PacBio prediction. The ONT models were trained under the six-fold BioProject holdout protocol. Below 2,000 fragments, we evaluated ten ONT training repeats against ten PacBio subsampling repeats. Within each training repeat, class probabilities were averaged across fold-specific models and model initialization seeds before classification. Macro-F1 was calculated for each training–test repeat pair and then averaged across pairs. The 2,000-fragment endpoint used one full-depth training and test condition.

For reduced test depth, the model configurations selected on the ONT core data were refitted on all 150 ONT samples at 2,000 fragments per sample. The resulting family-level XGBoost, species-level elastic net, genus-level taxonomy ABMIL, Evo2 ABMIL, GMM soft assignment and K-means models were applied to the PacBio data without further training or tuning. For K-means LDA, scores were averaged across nine separately evaluated replications. For each sample, we drew ten independent subsets at each depth from 5 to 1,500 fragments without replacement. All methods received the same subsets. At 2,000 fragments, all fragments were evaluated once.

Uncertainty in method differences in the depth-matched evaluation was assessed using 5,000 paired BioProject cluster bootstrap draws, stratified by project environment-label composition. We report pointwise 95% confidence intervals and approximate simultaneous confidence bands for the targeted comparisons. Figures show mean performance only, and uncertainty estimates are given in Supplementary Tables S17 and S18.

## Data availability

The metagenomic sequencing data are available from the NCBI Sequence Read Archive (SRA). Accession numbers for the ONT and PacBio dataset are provided in Supplementary Tables S1 and S15, respectively.

## Code availability

All code used in this study is available at https://github.com/QingDAI0225/environment_phenotype_learning_and_benchmark. The repository also contains the fixed ONT dataset splits, software environments and random seeds, the PacBio accession screening and selection, the read-level inputs, predictions at 2,000 fragments per sample, and the fragment subsets used in the depth analyses.

## Acknowledgement

The authors thank the Duke Center for Human Systems Immunology (CHSI) for providing the computation resources. We acknowledge the computational resources provided by NCShare, which is supported by National Science Foundation (NSF) grants OAC-2201525, OAC-2201105, and OAC-2430141.

## AI usage disclosure

During the preparation of this manuscript, the authors used ChatGPT (OpenAI) and Claude (Anthropic) to assist with language editing, sentence restructuring, and code debugging and refactoring. All AI-assisted text and code were independently reviewed, tested, and validated by the authors. The tool was not used autonomously to generate research data or draw scientific conclusions.

## Authors’ contribution

Qing Dai: Conceptualization, Data curation, Formal analysis, Investigation, Methodology, Software, Validation, Visualization, Writing - original draft, Writing - review & editing

Joshua Granek: Funding acquisition, Methodology, Project administration, Resources, Supervision, Writing - review

Claudia Gunsch: Funding acquisition, Project administration, Resources, Supervision, Writing - review

Pixu Shi: Conceptualization, Methodology, Supervision, Writing - review & editing Li Ma: Conceptualization, Methodology, Supervision, Writing - review & editing

## Funding

This work was supported primarily by the Engineering Research Centers Program of the National Science Foundation under NSF Cooperative Agreement No. EEC-2133504. Any opinions, findings and conclusions or recommendations expressed in this material are those of the author(s) and do not necessarily reflect those of the National Science Foundation. This research was also funded in part by the National Institute of General Medical Sciences, National Institutes of Health, grant number R01GM135440, and the Duke Microbiome Center. The content is solely the responsibility of the authors and does not necessarily represent the official views of the National Institutes of Health.

## Notes

### Competing Interest Statement

The authors have declared no competing interest.

