## Supplementary Information for "Read-level sequence representations retain sample information in sparse metagenomes"

### Supplementary Methods

### S1. Additional model details

Hyperparameter search spaces and fixed training settings for all models are listed in Supplementary Table S2.

#### S1.1. Taxonomic models

For elastic-net models, taxa detected in fewer than three training samples were excluded. For XGBoost, taxa outside the training vocabulary still contributed to the rank-specific abundance denominator but were not included as features. For taxonomy ABMIL, each taxon was represented by a learned embedding, its relative abundance among retained taxa and its log-count fraction. These representations were then aggregated using abundance-weighted attention.

Samples with no fragment assigned at the modeled rank, which occurred at low depth, were retained. XGBoost received all-zero feature vectors, and elastic net applied the same pseudo-count, CLR transform and standardization as for other samples. Taxonomy ABMIL used a learned empty-bag token when empty bags occurred during training. Otherwise, empty validation or test bags received the training class frequencies. In fixed-model test-time evaluation, empty bags instead received equal probabilities across all environments.

#### S1.2. Read-level models

The TNF features were not L2-normalized. For Evo2 ABMIL, model selection compared 56 combinations of architecture and preprocessing across the five inner folds. The five best candidates were retrained with two additional random seeds, and the final configuration maximized mean validation macro-F1 across the 15 fold-by-seed scores, with mean multiclass log loss breaking ties. For each of the 15 inner runs, we recorded the epoch with the highest validation score and used the median of these epochs as the number of epochs for retraining the selected configuration on the full development set.

### S2. Additional details for exact-taxid analysis

Read selection was capped at 15 reads per BioSample and 45 per source BioProject per environment. For each environment, the nested plan selected the largest feasible train/test count from 70/30, 35/15, 20/10 and 10/5. The resulting group budgets and candidate-pool coverage are listed in Supplementary Table S12.

Joint label permutations were accepted only if all nine nested plans remained feasible. We retained 5,000 compatible maps. For the macro-F1 sensitivity analysis, we used the equal-group mean of $\mathrm{F1}_i - 1/K_i$, where $K_i$ is the number of environments in group $i$. Permutation P values used the add-one correction [1]. Only converged classifier fits contributed to selection and evaluation.

### S3. Additional details for PacBio evaluation

#### S3.1. Ensembles and read subsets

The three-seed ensembles averaged predicted probabilities across the six configurations selected in the outer folds (Supplementary Methods S1.2), each refit with three seeds (18 members). The ten-seed ensemble contained 60 members, including the three-seed members. For K-means LDA, predictions from the six configurations were averaged within each of nine codebook/topic replications. Metrics were calculated for each replication and then averaged.

PacBio read subsets at different depths were generated separately and were not necessarily nested. Test-subset SE describes read-sampling variation, with the models and BioSamples fixed. In depth-matched evaluation, ABMIL and soft assignment with a Gaussian mixture model (GMM) used three initialization seeds per outer fold, whereas XGBoost and elastic net used one fit per fold. The 2,000-fragment endpoint used the six-fold holdout models.

#### S3.2. Paired BioProject cluster bootstrap

We generated 5,000 paired bootstrap draws separately within each PacBio panel [2]. Source BioProjects were stratified by the set of environments represented by their BioSamples. Within each stratum, the original number of projects was sampled with replacement. Each selected project's BioSamples received its bootstrap multiplicity, keeping multi-environment projects intact.

The same project weights were applied across methods, depths and training–test repeats. Macro-F1 was recomputed for each repeat combination and then averaged. Pointwise 95% confidence intervals used the 2.5th and 97.5th percentiles of paired differences.

Training repeats and read subsets were not resampled, so intervals are conditional on the fitted models and selected subsets. Between-project variability could not be estimated for strata containing only one project: typical wastewater, typical mixed gut–soil, and challenging freshwater.

#### S3.3. Simultaneous confidence bands

Approximate simultaneous 95% confidence bands were constructed separately for the comparison families defined in Supplementary Tables S17 and S18. For bootstrap draw $b$, let $\Delta_j^{(b)}$ denote the macro-F1 difference (Evo2 minus comparator) for contrast $j$, and $\widehat{\Delta}_j$ the observed difference. We calculated

$$M^{(b)} = \max_j \left| \Delta_j^{(b)} - \widehat{\Delta}_j \right|.$$

With $q_{0.95}$ denoting its 95th percentile, the band for contrast $j$ was

$$\left[ \widehat{\Delta}_j - q_{0.95},\ \widehat{\Delta}_j + q_{0.95} \right].$$

A band entirely above zero supported higher macro-F1 for the Evo2 method.

**Supplementary Table S1 | Core sample accessions and evaluation groups.**

| Environment | Group | Source BioProject | BioSample | SRA run |
|---|---|---|---|---|
| Freshwater | Group 1 | PRJNA1273015 | SAMN49017339 | SRR33985127 |
| Freshwater | Group 1 | PRJNA1273015 | SAMN49017340 | SRR33985126 |
| Freshwater | Group 1 | PRJNA1273015 | SAMN49017342 | SRR33985124 |
| Freshwater | Group 1 | PRJNA1273015 | SAMN49017344 | SRR33985122 |
| Freshwater | Group 1 | PRJNA1273015 | SAMN49017347 | SRR33985139 |
| Freshwater | Group 2 | PRJNA1353574 | SAMN52931861 | SRR35908925 |
| Freshwater | Group 2 | PRJNA1353574 | SAMN52931863 | SRR35908923 |
| Freshwater | Group 2 | PRJNA1353574 | SAMN52931873 | SRR35908890 |
| Freshwater | Group 2 | PRJNA1353574 | SAMN52931874 | SRR35908889 |
| Freshwater | Group 2 | PRJNA1353574 | SAMN52931875 | SRR35908888 |
| Freshwater | Group 3 | PRJNA1403057 | SAMN54617369 | SRR36837911 |
| Freshwater | Group 3 | PRJNA1403057 | SAMN54617386 | SRR36837892 |
| Freshwater | Group 3 | PRJNA1403057 | SAMN54617430 | SRR36837812 |
| Freshwater | Group 3 | PRJNA1403057 | SAMN54617512 | SRR36837969 |
| Freshwater | Group 3 | PRJNA1403057 | SAMN54617590 | SRR36837882 |
| Freshwater | Group 4 | PRJNA998834 | SAMN36715175 | SRR25429050 |
| Freshwater | Group 4 | PRJNA998834 | SAMN36715176 | SRR25429048 |
| Freshwater | Group 4 | PRJNA998834 | SAMN36715177 | SRR25429046 |
| Freshwater | Group 4 | PRJNA998834 | SAMN36715180 | SRR25429072 |
| Freshwater | Group 4 | PRJNA998834 | SAMN36715181 | SRR25429070 |
| Freshwater | Group 5 | PRJNA1260690 | SAMN48401277 | SRR33480272 |
| Freshwater | Group 5 | PRJNA1260691 | SAMN48401278 | SRR33480271 |
| Freshwater | Group 5 | PRJNA1441095 | SAMN56640861 | SRR37721768 |
| Freshwater | Group 5 | PRJNA1441095 | SAMN56640862 | SRR37721767 |
| Freshwater | Group 5 | PRJNA1441095 | SAMN56640863 | SRR37721766 |
| Freshwater | Group 6 | PRJNA673084 | SAMN16587865 | SRR12938551 |
| Freshwater | Group 6 | PRJNA787609 | SAMN24039389 | SRR17230300 |
| Freshwater | Group 6 | PRJNA812770 | SAMN26429407 | SRR18278430 |
| Freshwater | Group 6 | PRJNA1138194 | SAMN42678425 | SRR29927061 |
| Freshwater | Group 6 | PRJNA1293540 | SAMN50024802 | SRR34704838 |
| Gut | Group 1 | PRJNA1020557 | SAMN37525405 | SRR26157592 |
| Gut | Group 1 | PRJNA1020557 | SAMN37525409 | SRR26157588 |
| Gut | Group 1 | PRJNA1020557 | SAMN37525423 | SRR26157601 |
| Gut | Group 1 | PRJNA1020557 | SAMN37525425 | SRR26157599 |
| Gut | Group 1 | PRJNA1020557 | SAMN37525426 | SRR26157598 |
| Gut | Group 2 | PRJNA1095378 | SAMN40717046 | SRR28523869 |
| Gut | Group 2 | PRJNA1095378 | SAMN40717048 | SRR28523824 |
| Gut | Group 2 | PRJNA1095378 | SAMN40717049 | SRR28523847 |

| Environment | Group | Source BioProject | BioSample | SRA run |
|---|---|---|---|---|
| Gut | Group 2 | PRJNA1095378 | SAMN40717074 | SRR28523871 |
| Gut | Group 2 | PRJNA1095378 | SAMN40717093 | SRR28523825 |
| Gut | Group 3 | PRJNA1123839 | SAMN41824537 | SRR29408830 |
| Gut | Group 3 | PRJNA1123839 | SAMN41824538 | SRR29408829 |
| Gut | Group 3 | PRJNA1123839 | SAMN41824539 | SRR29408825 |
| Gut | Group 3 | PRJNA1123839 | SAMN41824541 | SRR29408823 |
| Gut | Group 3 | PRJNA1123839 | SAMN41824542 | SRR29408822 |
| Gut | Group 4 | PRJNA1139951 | SAMN42799962 | SRR29981085 |
| Gut | Group 4 | PRJNA1139951 | SAMN42799963 | SRR29981084 |
| Gut | Group 4 | PRJNA1139951 | SAMN42799967 | SRR29980961 |
| Gut | Group 4 | PRJNA1139951 | SAMN42799986 | SRR29980988 |
| Gut | Group 4 | PRJNA1139951 | SAMN42799989 | SRR29980985 |
| Gut | Group 5 | PRJNA1260441 | SAMN48451578 | SRR33541087 |
| Gut | Group 5 | PRJNA1260441 | SAMN48451583 | SRR33541072 |
| Gut | Group 5 | PRJNA1260441 | SAMN48451590 | SRR33541083 |
| Gut | Group 5 | PRJNA1260441 | SAMN48451595 | SRR33541078 |
| Gut | Group 5 | PRJNA1260441 | SAMN48451596 | SRR33541077 |
| Gut | Group 6 | PRJNA820119 | SAMN26980317 | SRR18491154 |
| Gut | Group 6 | PRJNA820119 | SAMN26980318 | SRR18491153 |
| Gut | Group 6 | PRJNA820119 | SAMN26980372 | SRR18491009 |
| Gut | Group 6 | PRJNA820119 | SAMN26980399 | SRR18491323 |
| Gut | Group 6 | PRJNA820119 | SAMN26980431 | SRR18491140 |
| Marine | Group 1 | PRJNA1231276 | SAMN47385649 | SRR32726890 |
| Marine | Group 1 | PRJNA1231276 | SAMN47385651 | SRR32726888 |
| Marine | Group 1 | PRJNA1231276 | SAMN47385654 | SRR32726885 |
| Marine | Group 1 | PRJNA1231276 | SAMN47385655 | SRR32726884 |
| Marine | Group 1 | PRJNA1231276 | SAMN47385657 | SRR32726892 |
| Marine | Group 2 | PRJNA1320681 | SAMN51758053 | SRR35559065 |
| Marine | Group 2 | PRJNA1320681 | SAMN51758054 | SRR35559064 |
| Marine | Group 2 | PRJNA1320681 | SAMN51758058 | SRR35559060 |
| Marine | Group 2 | PRJNA1320681 | SAMN51758059 | SRR35559059 |
| Marine | Group 2 | PRJNA1320681 | SAMN51758060 | SRR35559058 |
| Marine | Group 3 | PRJNA753671 | SAMN20704184 | SRR15422108 |
| Marine | Group 3 | PRJNA753671 | SAMN20704185 | SRR15422107 |
| Marine | Group 3 | PRJNA753671 | SAMN20704187 | SRR15422106 |
| Marine | Group 3 | PRJNA753671 | SAMN20704188 | SRR15422105 |
| Marine | Group 3 | PRJNA753671 | SAMN20704189 | SRR15422104 |
| Marine | Group 4 | PRJNA895741 | SAMN31521989 | SRR22097337 |
| Marine | Group 4 | PRJNA895741 | SAMN31521991 | SRR22097335 |
| Marine | Group 4 | PRJNA895741 | SAMN31521992 | SRR22097334 |
| Marine | Group 4 | PRJNA895741 | SAMN31521993 | SRR22097333 |

| **Environment** | **Group** | **Source BioProject** | **BioSample** | **SRA run** |
| --- | --- | --- | --- | --- |
| Marine | Group 4 | PRJNA895741 | SAMN31521995 | SRR22097331 |
| Marine | Group 5 | PRJNA674982 | SAMN16686072 | SRR13009788 |
| Marine | Group 5 | PRJNA796793 | SAMN24918765 | SRR17610104 |
| Marine | Group 5 | PRJNA796793 | SAMN24918768 | SRR17610101 |
| Marine | Group 5 | PRJNA796793 | SAMN24918773 | SRR17610108 |
| Marine | Group 5 | PRJNA796793 | SAMN24918774 | SRR17610107 |
| Marine | Group 6 | PRJNA529454 | SAMN13162580 | SRR10378147 |
| Marine | Group 6 | PRJNA529454 | SAMN13840180 | SRR10881655 |
| Marine | Group 6 | PRJNA911607 | SAMN32187812 | SRR22704846 |
| Marine | Group 6 | PRJNA1248896 | SAMN47871426 | SRR33094016 |
| Marine | Group 6 | PRJNA1248896 | SAMN47871428 | SRR33094018 |
| Soil | Group 1 | PRJNA1104253 | SAMN41098630 | SRR28820045 |
| Soil | Group 1 | PRJNA1104253 | SAMN41098631 | SRR28820044 |
| Soil | Group 1 | PRJNA1104253 | SAMN41098650 | SRR28819995 |
| Soil | Group 1 | PRJNA1104253 | SAMN41098675 | SRR28820024 |
| Soil | Group 1 | PRJNA1104253 | SAMN41098699 | SRR28819969 |
| Soil | Group 2 | PRJNA1130143 | SAMN42186205 | SRR29660163 |
| Soil | Group 2 | PRJNA1130143 | SAMN42186206 | SRR29660162 |
| Soil | Group 2 | PRJNA1130143 | SAMN42186207 | SRR29660151 |
| Soil | Group 2 | PRJNA1130143 | SAMN42186210 | SRR29660118 |
| Soil | Group 2 | PRJNA1130143 | SAMN42186221 | SRR29660155 |
| Soil | Group 3 | PRJNA1257062 | SAMN50166958 | SRR34680184 |
| Soil | Group 3 | PRJNA1257062 | SAMN50166959 | SRR34680173 |
| Soil | Group 3 | PRJNA1257062 | SAMN50166968 | SRR34680182 |
| Soil | Group 3 | PRJNA1257062 | SAMN50166969 | SRR34680181 |
| Soil | Group 3 | PRJNA1257062 | SAMN50166976 | SRR34680174 |
| Soil | Group 4 | PRJNA1400213 | SAMN54531765 | SRR36743513 |
| Soil | Group 4 | PRJNA1400213 | SAMN54531877 | SRR36743541 |
| Soil | Group 4 | PRJNA1400213 | SAMN54531883 | SRR36743558 |
| Soil | Group 4 | PRJNA1400213 | SAMN54531886 | SRR36743540 |
| Soil | Group 4 | PRJNA1400213 | SAMN54531887 | SRR36743539 |
| Soil | Group 5 | PRJNA1424695 | SAMN55401408 | SRR37261878 |
| Soil | Group 5 | PRJNA1424695 | SAMN55401409 | SRR37261877 |
| Soil | Group 5 | PRJNA1424695 | SAMN55401410 | SRR37261876 |
| Soil | Group 5 | PRJNA1424695 | SAMN55401413 | SRR37261884 |
| Soil | Group 5 | PRJNA1424695 | SAMN55401414 | SRR37261883 |
| Soil | Group 6 | PRJNA741237 | SAMN19842266 | SRR14908490 |
| Soil | Group 6 | PRJNA741237 | SAMN19842270 | SRR14908485 |
| Soil | Group 6 | PRJNA741237 | SAMN19842271 | SRR14908484 |
| Soil | Group 6 | PRJNA741237 | SAMN19842274 | SRR14908481 |
| Soil | Group 6 | PRJNA741237 | SAMN19842275 | SRR14908480 |

| Environment | Group | Source BioProject | BioSample | SRA run |
|---|---|---|---|---|
| Wastewater | Group 1 | PRJNA1134722 | SAMN42435362 | SRR29786059 |
| Wastewater | Group 1 | PRJNA1134722 | SAMN42435372 | SRR29786057 |
| Wastewater | Group 1 | PRJNA1134722 | SAMN42435374 | SRR29786055 |
| Wastewater | Group 1 | PRJNA1134722 | SAMN42435376 | SRR29786053 |
| Wastewater | Group 1 | PRJNA1134722 | SAMN42435377 | SRR29786052 |
| Wastewater | Group 2 | PRJNA1207805 | SAMN46157761 | SRR32022410 |
| Wastewater | Group 2 | PRJNA1207805 | SAMN46157766 | SRR32022404 |
| Wastewater | Group 2 | PRJNA1207805 | SAMN46157767 | SRR32022317 |
| Wastewater | Group 2 | PRJNA1207805 | SAMN46157776 | SRR32022307 |
| Wastewater | Group 2 | PRJNA1207805 | SAMN46157864 | SRR32022392 |
| Wastewater | Group 3 | PRJNA527877 | SAMN11566773 | SRR9007739 |
| Wastewater | Group 3 | PRJNA527877 | SAMN11566775 | SRR9007741 |
| Wastewater | Group 3 | PRJNA527877 | SAMN14737339 | SRR11626799 |
| Wastewater | Group 3 | PRJNA527877 | SAMN14737341 | SRR11626797 |
| Wastewater | Group 3 | PRJNA527877 | SAMN14737345 | SRR11626793 |
| Wastewater | Group 4 | PRJNA672704 | SAMN16575658 | SRR12917048 |
| Wastewater | Group 4 | PRJNA672704 | SAMN16575659 | SRR12917047 |
| Wastewater | Group 4 | PRJNA672704 | SAMN16575660 | SRR12917046 |
| Wastewater | Group 4 | PRJNA672704 | SAMN16575664 | SRR12917042 |
| Wastewater | Group 4 | PRJNA672704 | SAMN16575669 | SRR12917036 |
| Wastewater | Group 5 | PRJNA977080 | SAMN35448956 | SRR24775682 |
| Wastewater | Group 5 | PRJNA977080 | SAMN35448957 | SRR24775681 |
| Wastewater | Group 5 | PRJNA977080 | SAMN35448961 | SRR24775677 |
| Wastewater | Group 5 | PRJNA977080 | SAMN35448964 | SRR24775684 |
| Wastewater | Group 5 | PRJNA977080 | SAMN35448965 | SRR24775683 |
| Wastewater | Group 6 | PRJNA728386 | SAMN19078998 | SRR14493008 |
| Wastewater | Group 6 | PRJNA728386 | SAMN19079000 | SRR14493006 |
| Wastewater | Group 6 | PRJNA728386 | SAMN19079002 | SRR14493004 |
| Wastewater | Group 6 | PRJNA853368 | SAMN29378058 | SRR20000439 |
| Wastewater | Group 6 | PRJNA853368 | SAMN29379773 | SRR20000437 |

Candidate ONT metagenomic runs from the SRA [3] required LibrarySource=METAGENOMIC, LibraryStrategy=WGS and LibrarySelection=RANDOM, at least 10,000 reads, 10 million bases and a mean read length of 1,000 bp. Amplicon or marker-gene data, RNA sequencing, isolates, assemblies or bins, controls, mock communities and synthetic libraries were excluded. Within each environment, Group $k$ defines outer test fold $k$; smaller BioProjects could be combined into one benchmark group. Labels are broad source categories and include beach water, hospital wastewater, stream biofilms and water–sediment mixtures; some retained records had limited specimen metadata.

**Supplementary Table S2 | Search spaces and fixed training settings.**

| Method | Parameter | Candidates or fixed setting |
| --- | --- | --- |
| Taxonomy elastic net | $C$ | 0.01, 0.03, 0.1, 0.3, 1, 3, 10 |
| Taxonomy elastic net | L1 ratio | 0.1, 0.3, 0.5, 0.7, 0.9 |
| Taxonomy elastic net | Solver / iterations | SAGA / at most 20,000 |
| Taxonomy XGBoost | Trees / maximum depth | 200–1,000 / 2–5 |
| Taxonomy XGBoost | Learning rate | 0.02–0.10 (log-uniform) |
| Taxonomy XGBoost | Row / column subsampling | 0.6–1 / 0.3–1 (uniform) |
| Taxonomy XGBoost | Minimum child weight / L2 penalty | 1–12 / 1–25 (log-uniform) |
| Taxonomy XGBoost | L1 penalty / minimum split loss | 0–2.5 / 0–0.5 (uniform) |
| Taxonomy XGBoost | Classifier search | Two reference and 64 random configurations |
| Taxonomy ABMIL | Taxon embedding / attention width | 16–96, in steps of 16 |
| Taxonomy ABMIL | Attention / classifier head | Standard or gated / linear or one hidden layer |
| Taxonomy ABMIL | Classifier hidden width | 16–96, in steps of 16, when applicable |
| Taxonomy ABMIL | Dropout | 0–0.30, in steps of 0.05 |
| Taxonomy ABMIL | Learning rate | $3 \times 10^{-4}$–$4 \times 10^{-3}$ (log-uniform) |
| Taxonomy ABMIL | Weight decay | Zero or $10^{-6}$–$10^{-3}$ (log-uniform) |
| Taxonomy ABMIL | Search / training limit | 28 Optuna trials / 150 epochs |
| Evo2 ABMIL | PCA dimensions | 0 (none), 32, 64, 128, 256, 384, 512, 768, 1,024, 1,536, 2,048 |
| Evo2 ABMIL | Encoder layers / width | 1–3 / 128–512, in steps of 32 |
| Evo2 ABMIL | Residual / layer normalization | Optional residual connections for depth at least two / optional normalization |
| Evo2 ABMIL | Attention / width | Standard or gated / 64–256, in steps of 32 |
| Evo2 ABMIL | Classifier head / hidden width | Linear, MLP or residual / 64–256, in steps of 32, when applicable |
| Evo2 ABMIL | Dropout | 0–0.30, in steps of 0.05 |
| Evo2 ABMIL | Learning rate | $5 \times 10^{-4}$–$4 \times 10^{-3}$ (log-uniform) |
| Evo2 ABMIL | Weight decay | Zero or $10^{-6}$–$10^{-3}$ (log-uniform) |
| Evo2 ABMIL | Search / training limit | 56 Optuna trials / 150 epochs |
| Evo2 ABMIL | Refit batch size | Eight BioSample bags, using all selected reads in each bag |
| Component ablations | Additional search / seeds | No additional search; selected Evo2 ABMIL settings / three initialization seeds |
| GMM soft assignment | PCA dimensions | 32, 64, 128, 256 |
| GMM soft assignment | GMM components / covariance | 32, 64, 128 / diagonal |
| GMM soft assignment | Composition transform | None; standardization; or CLR with offset $10^{-6}$ on closed proportions, followed by standardization |
| GMM soft assignment | Classifier | L2 logistic regression, elastic-net logistic regression, or SDA |
| GMM soft assignment | Logistic $C$ / elastic-net L1 ratio | 0.01, 0.1, 1, 10 / 0.1, 0.5, 0.9 |

**Supplementary Table S2 (continued)**

| Method | Parameter | Candidates or fixed setting |
| --- | --- | --- |
| GMM soft assignment | SDA covariance | Automatic Ledoit–Wolf shrinkage |
| GMM soft assignment | PCA / GMM fitting caps | 50,000 / 100,000 training reads |
| GMM soft assignment | Search / seeds | 612 combinations / three independent mixture and classifier fits |
| K-means–XGBoost | Codebook size $K$ / features | 64, 128, 256, 512 / abundance or centroiddiag |
| K-means–XGBoost | MiniBatchKMeans batch / initializations | 8,192 / ten |
| K-means–XGBoost | Clustering iterations / reassignment ratio | At most 300 / 0.01 |
| K-means–XGBoost | Classifier search | Two reference and 22 random configurations; tree ranges as for taxonomy XGBoost |
| K-means–LDA | Codebook size $K$ / topics | 64, 128, 256, 512 / 8, 16, 32 |
| K-means–LDA | Logistic-regression $C$ | 0.01, 0.1, 1, 10, 100 |
| K-means–LDA | Input count scaling | Codeword counts scaled to a total of 2,000 |
| K-means–LDA | LDA / classifier iterations | At most 100 / 5,000 |
| K-means–LDA | Replications | Three codebook seeds crossed with three LDA seeds |
| Exact-taxid classifiers | Penalty / solver / class weights | L2 / L-BFGS / balanced |
| Exact-taxid classifiers | $C$ | $10^{-6}$, $10^{-5}$, $10^{-4}$, $10^{-3}$, $10^{-2}$, $10^{-1}$, 1, 10, $10^2$, $10^3$, $10^4$ |
| Exact-taxid classifiers | Iterations | At most 20,000 |

Core models used the BioProject-disjoint nested selection rule described in main Methods, Section 4.1. Taxonomy and Evo2 ABMIL used 28 and 56 Optuna trials [4], respectively; their five leading candidates were repeated with two additional seeds, following the fold-by-seed selection and refit procedure in Supplementary S1.2. Search budgets therefore differed among methods. The component ablations inherited the selected Evo2 ABMIL settings. Exact-taxid classifiers were selected by mean inner-fold balanced accuracy, with ties favoring smaller $C$. SAGA [5], the elastic-net solver; MLP, multilayer perceptron; SDA, shrinkage discriminant analysis; CLR, centered log-ratio transformation. Selected core settings are given in Supplementary Tables S3–S9.

**Supplementary Table S3 | Elastic-net settings and convergence.**

| Rank | Fold | C | L1 ratio | Refit iterations | Converged |
|---|---|---|---|---|---|
| family | 1 | 10 | 0.1 | 2234 | True |
| family | 2 | 10 | 0.5 | 3643 | True |
| family | 3 | 10 | 0.9 | 4586 | True |
| family | 4 | 0.3 | 0.1 | 567 | True |
| family | 5 | 0.3 | 0.1 | 615 | True |
| family | 6 | 10 | 0.3 | 3526 | True |
| genus | 1 | 10 | 0.9 | 4711 | True |
| genus | 2 | 10 | 0.5 | 4259 | True |
| genus | 3 | 10 | 0.5 | 4627 | True |
| genus | 4 | 10 | 0.9 | 4329 | True |
| genus | 5 | 3 | 0.7 | 5037 | True |
| genus | 6 | 10 | 0.7 | 4150 | True |
| species | 1 | 10 | 0.7 | 4785 | True |
| species | 2 | 10 | 0.3 | 4457 | True |
| species | 3 | 3 | 0.5 | 4247 | True |
| species | 4 | 3 | 0.7 | 5802 | True |
| species | 5 | 10 | 0.3 | 3756 | True |
| species | 6 | 3 | 0.5 | 4602 | True |

**Supplementary Table S4 | XGBoost settings.**

| Rank | Fold | Trial | Trees | Depth | LR | Row | Column | Child | L2 | L1 | Gamma |
| --- | --- | --- | --- | --- | --- | --- | --- | --- | --- | --- | --- |
| family | 1 | random_50 | 254 | 4 | 0.082687 | 0.66397 | 0.71844 | 3.2509 | 2.0119 | 0.63653 | 0.1691 |
| family | 2 | random_58 | 201 | 3 | 0.039151 | 0.79854 | 0.40278 | 1.6425 | 1.0046 | 1.2368 | 0.35451 |
| family | 3 | random_27 | 829 | 2 | 0.080841 | 0.87002 | 0.50927 | 1.9442 | 1.3829 | 1.2683 | 0.17428 |
| family | 4 | random_13 | 471 | 4 | 0.057299 | 0.9363 | 0.427 | 1.8139 | 1.7356 | 0.20221 | 0.058811 |
| family | 5 | random_11 | 368 | 2 | 0.025404 | 0.85083 | 0.79573 | 1.9822 | 1.642 | 1.4917 | 0.33164 |
| family | 6 | random_43 | 638 | 4 | 0.032943 | 0.88364 | 0.45467 | 1.0812 | 8.3663 | 0.064869 | 0.25247 |
| genus | 1 | random_03 | 817 | 5 | 0.030768 | 0.87533 | 0.68705 | 1.8328 | 2.7734 | 0.73158 | 0.0028111 |
| genus | 2 | random_03 | 817 | 5 | 0.030768 | 0.87533 | 0.68705 | 1.8328 | 2.7734 | 0.73158 | 0.0028111 |
| genus | 3 | random_35 | 526 | 3 | 0.090396 | 0.78453 | 0.70811 | 1.5071 | 1.5448 | 0.92414 | 0.087764 |
| genus | 4 | random_13 | 471 | 4 | 0.057299 | 0.9363 | 0.427 | 1.8139 | 1.7356 | 0.20221 | 0.058811 |
| genus | 5 | random_17 | 551 | 4 | 0.021639 | 0.82257 | 0.78152 | 3.1035 | 1.3776 | 1.1643 | 0.19063 |
| genus | 6 | random_43 | 638 | 4 | 0.032943 | 0.88364 | 0.45467 | 1.0812 | 8.3663 | 0.064869 | 0.25247 |
| species | 1 | random_18 | 474 | 3 | 0.034954 | 0.96167 | 0.4056 | 2.1617 | 2.0347 | 0.13121 | 0.26493 |
| species | 2 | xgb_tax_sparse_ref | 500 | 2 | 0.05 | 0.8 | 0.2 | 3 | 12 | 1 | 0.2 |
| species | 3 | xgb_tax_sparse_ref | 500 | 2 | 0.05 | 0.8 | 0.2 | 3 | 12 | 1 | 0.2 |
| species | 4 | xgb_base_ref | 300 | 3 | 0.05 | 0.9 | 0.9 | 1 | 1 | 0 | 0 |
| species | 5 | random_18 | 474 | 3 | 0.034954 | 0.96167 | 0.4056 | 2.1617 | 2.0347 | 0.13121 | 0.26493 |
| species | 6 | random_43 | 638 | 4 | 0.032943 | 0.88364 | 0.45467 | 1.0812 | 8.3663 | 0.064869 | 0.25247 |

LR, learning rate; Row, row-subsampling fraction; Column, column-subsampling fraction; Child, minimum child weight; L2 and L1, regularization penalties; Gamma, minimum split loss.

**Supplementary Table S5 | Selected taxonomy ABMIL settings by rank and outer fold.**

| Rank | Fold | Trial | Epochs | Taxon dim. | Attn. dim. | Attention | Head | Head dim. | Dropout | LR | WD |
|---|---|---|---|---|---|---|---|---|---|---|---|
| family | 1 | 24 | 38 | 32 | 80 | gated | mlp | 96 | 0.25 | 0.0038678 | 3.5148e-05 |
| family | 2 | 19 | 57 | 48 | 32 | gated | mlp | 96 | 0.1 | 0.0037257 | 0 |
| family | 3 | 17 | 39 | 96 | 32 | gated | mlp | 32 | 0.25 | 0.0025509 | 9.3566e-06 |
| family | 4 | 24 | 55 | 64 | 32 | standard | mlp | 64 | 0.2 | 0.0023264 | 0 |
| family | 5 | 23 | 43 | 64 | 32 | standard | mlp | 96 | 0.25 | 0.0037404 | 0.00096077 |
| family | 6 | 18 | 43 | 16 | 48 | standard | linear | 0 | 0.3 | 0.002884 | 3.0192e-05 |
| genus | 1 | 16 | 60 | 48 | 64 | standard | mlp | 64 | 0.25 | 0.0035547 | 0 |
| genus | 2 | 9 | 46 | 32 | 32 | standard | mlp | 64 | 0.05 | 0.0030672 | 0 |
| genus | 3 | 15 | 38 | 48 | 64 | standard | linear | 0 | 0.15 | 0.003079 | 9.9995e-05 |
| genus | 4 | 10 | 40 | 80 | 96 | gated | mlp | 64 | 0.05 | 0.0019862 | 0 |
| genus | 5 | 14 | 44 | 48 | 48 | standard | linear | 0 | 0 | 0.00062297 | 0 |
| genus | 6 | 24 | 45 | 16 | 32 | gated | linear | 0 | 0.25 | 0.0032263 | 0.0001725 |
| species | 1 | 19 | 49 | 48 | 80 | standard | linear | 0 | 0.2 | 0.0025583 | 0 |
| species | 2 | 24 | 29 | 16 | 16 | standard | linear | 0 | 0.1 | 0.003349 | 1.8509e-05 |
| species | 3 | 13 | 46 | 96 | 80 | gated | mlp | 80 | 0 | 0.001478 | 9.6593e-06 |
| species | 4 | 22 | 59 | 16 | 16 | gated | mlp | 96 | 0.25 | 0.0038874 | 0 |
| species | 5 | 13 | 44 | 16 | 32 | standard | mlp | 96 | 0.05 | 0.0036166 | 0 |
| species | 6 | 24 | 43 | 80 | 64 | standard | mlp | 80 | 0.3 | 0.0034501 | 0.00017799 |

Attn., attention; dim., hidden dimension; MLP, multilayer perceptron; LR, learning rate; WD, weight decay. A head dimension of zero denotes a linear head without a hidden layer.

**Supplementary Table S6 | Selected Evo2 ABMIL architectures and training settings.**

| Parameter | Fold 1 | Fold 2 | Fold 3 | Fold 4 | Fold 5 | Fold 6 |
| --- | --- | --- | --- | --- | --- | --- |
| Trial | 43 | 38 | 15 | 47 | 43 | 27 |
| Refit epochs | 66 | 19 | 15 | 20 | 54 | 15 |
| PCA dimensions | 2048 | 1536 | 512 | 2048 | 1024 | 2048 |
| Pooling | standard | gated | standard | standard | gated | gated |
| Encoder width | 480 | 128 | 192 | 320 | 192 | 480 |
| Encoder layers | 1 | 1 | 3 | 3 | 3 | 1 |
| Residual mode | none | none | residual | none | residual | none |
| Layer normalization | yes | yes | yes | yes | yes | yes |
| Attention width | 128 | 96 | 192 | 256 | 64 | 256 |
| Head | linear | linear | linear | linear | linear | linear |
| Dropout | 0.1 | 0.05 | 0.05 | 0.15 | 0.1 | 0 |
| Learning rate | 0.0026771 | 0.0034518 | 0.0016881 | 0.00060684 | 0.0012096 | 0.0017652 |
| Weight decay | 0 | 0 | 4.7755e-06 | 0 | 0.0001062 | 4.1776e-06 |

The ten-seed ensemble included the three primary seeds plus seven additional initializations with the listed fold-specific settings. PCA, principal component analysis.

**Supplementary Table S7 | GMM soft assignment settings.**

| Fold | PCA | GMM components | Transform | Classifier | C | L1 ratio |
| --- | --- | --- | --- | --- | --- | --- |
| 1 | 256 | 128 | CLR + standard | SDA | — | — |
| 2 | 256 | 128 | CLR + standard | Elastic net | 10.0 | 0.9 |
| 3 | 256 | 128 | CLR + standard | Elastic net | 0.01 | 0.1 |
| 4 | 256 | 128 | CLR + standard | SDA | — | — |
| 5 | 256 | 128 | CLR + standard | Elastic net | 10.0 | 0.5 |
| 6 | 256 | 128 | CLR + standard | Elastic net | 1.0 | 0.1 |

SDA, shrinkage discriminant analysis; CLR, centered log-ratio transformation. Dashes indicate parameters not used by SDA.

**Supplementary Table S8 | Selected K-means–XGBoost settings.**

| Fold | Feature | K | Trial | Trees | Depth | LR | Row | Column | Child | L2 | L1 | Gamma |
|---|---|---|---|---|---|---|---|---|---|---|---|---|
| 1 | centroiddiag | 128 | random_09 | 211 | 5 | 0.031175 | 0.9478 | 0.4108 | 4.022 | 11.204 | 0.2805 | 0.41823 |
| 2 | abundance | 256 | random_09 | 211 | 5 | 0.031175 | 0.9478 | 0.4108 | 4.022 | 11.204 | 0.2805 | 0.41823 |
| 3 | centroiddiag | 128 | random_05 | 539 | 3 | 0.020442 | 0.91451 | 0.4816 | 1.961 | 2.6017 | 1.1605 | 0.0002878 |
| 4 | abundance | 128 | random_04 | 277 | 4 | 0.075152 | 0.6332 | 0.4318 | 2.8148 | 3.4115 | 0.43127 | 0.30789 |
| 5 | abundance | 128 | random_05 | 539 | 3 | 0.020442 | 0.91451 | 0.4816 | 1.961 | 2.6017 | 1.1605 | 0.0002878 |
| 6 | centroiddiag | 512 | xgb_base_ref | 300 | 3 | 0.05 | 0.9 | 0.9 | 1 | 1 | 0 | 0 |

Abundance is the fraction of reads assigned to each codeword. Centroiddiag concatenates abundance, the mean and SD of assigned-read centroid distances, and the fraction exceeding that centroid's outer-training 95th-percentile distance; empty codewords receive zero diagnostics, giving $4K$ features. Codebooks and distance thresholds were fitted on outer-training reads and reused during inner validation; outer-test reads were excluded. Other abbreviations follow Supplementary Table S4. Values are displayed to five significant digits.

**Supplementary Table S9 | K-means–LDA settings.**

| Codebook seed | LDA seed | Outer fold | K | Topics | C |
|---|---|---|---|---|---|
| 1 | 1 | 1 | 512 | 32 | 0.01 |
| 1 | 1 | 2 | 256 | 32 | 0.1 |
| 1 | 1 | 3 | 512 | 16 | 10.0 |
| 1 | 1 | 4 | 512 | 32 | 10.0 |
| 1 | 1 | 5 | 512 | 32 | 0.01 |
| 1 | 1 | 6 | 256 | 32 | 10.0 |
| 1 | 2 | 1 | 256 | 32 | 0.01 |
| 1 | 2 | 2 | 256 | 16 | 10.0 |
| 1 | 2 | 3 | 256 | 32 | 1.0 |
| 1 | 2 | 4 | 128 | 16 | 10.0 |
| 1 | 2 | 5 | 256 | 16 | 1.0 |
| 1 | 2 | 6 | 512 | 32 | 0.1 |
| 1 | 3 | 1 | 128 | 32 | 10.0 |
| 1 | 3 | 2 | 256 | 32 | 1.0 |
| 1 | 3 | 3 | 256 | 16 | 100.0 |
| 1 | 3 | 4 | 512 | 32 | 1.0 |
| 1 | 3 | 5 | 256 | 32 | 0.01 |
| 1 | 3 | 6 | 512 | 32 | 0.01 |
| 2 | 1 | 1 | 256 | 32 | 1.0 |
| 2 | 1 | 2 | 256 | 16 | 10.0 |
| 2 | 1 | 3 | 512 | 32 | 0.01 |
| 2 | 1 | 4 | 256 | 32 | 0.1 |
| 2 | 1 | 5 | 512 | 16 | 1.0 |
| 2 | 1 | 6 | 128 | 32 | 0.01 |
| 2 | 2 | 1 | 256 | 32 | 0.01 |
| 2 | 2 | 2 | 512 | 32 | 100.0 |
| 2 | 2 | 3 | 512 | 16 | 100.0 |
| 2 | 2 | 4 | 256 | 16 | 1.0 |
| 2 | 2 | 5 | 128 | 32 | 0.01 |
| 2 | 2 | 6 | 512 | 32 | 0.1 |
| 2 | 3 | 1 | 512 | 16 | 1.0 |
| 2 | 3 | 2 | 256 | 32 | 0.1 |
| 2 | 3 | 3 | 128 | 32 | 0.1 |
| 2 | 3 | 4 | 256 | 16 | 10.0 |
| 2 | 3 | 5 | 512 | 32 | 0.1 |
| 2 | 3 | 6 | 512 | 32 | 0.01 |
| 3 | 1 | 1 | 256 | 32 | 0.01 |
| 3 | 1 | 2 | 128 | 32 | 0.01 |

| Codebook seed | LDA seed | Outer fold | K | Topics | C |
|---|---|---|---|---|---|
| 3 | 1 | 3 | 128 | 32 | 1.0 |
| 3 | 1 | 4 | 256 | 16 | 1.0 |
| 3 | 1 | 5 | 256 | 32 | 100.0 |
| 3 | 1 | 6 | 512 | 32 | 0.1 |
| 3 | 2 | 1 | 512 | 16 | 10.0 |
| 3 | 2 | 2 | 512 | 16 | 10.0 |
| 3 | 2 | 3 | 256 | 16 | 10.0 |
| 3 | 2 | 4 | 256 | 16 | 10.0 |
| 3 | 2 | 5 | 512 | 32 | 1.0 |
| 3 | 2 | 6 | 256 | 32 | 100.0 |
| 3 | 3 | 1 | 256 | 32 | 0.01 |
| 3 | 3 | 2 | 256 | 32 | 1.0 |
| 3 | 3 | 3 | 256 | 32 | 100.0 |
| 3 | 3 | 4 | 512 | 16 | 10.0 |
| 3 | 3 | 5 | 512 | 16 | 1.0 |
| 3 | 3 | 6 | 256 | 32 | 10.0 |

LDA, latent Dirichlet allocation. Rows identify codebook/topic-seed replications and outer folds. Some inner LDA fits reached the 100-iteration limit.

**Supplementary Table S10 | Software versions.**

| Method environment | Python | scikit-learn | XGBoost | PyTorch | Optuna |
| --- | --- | --- | --- | --- | --- |
| Taxonomy ML | 3.12.14 | 1.9.1 | 3.4.2 | — | — |
| Taxonomy/Evo2 ABMIL | 3.12.14 | 1.9.0 | — | 2.5.1 | 4.9.0 |
| GMM soft assignment | 3.12.13 | 1.9.0 | — | 2.5.1 | — |
| K-means XGBoost/LDA | 3.12.14 | 1.9.1 | 3.4.2 | — | — |

Dashes indicate versions not reported for the corresponding method. Package references: scikit-learn [6]; PyTorch [7].

**Supplementary Table S11 | Taxonomy rank and classifier comparison.**

| Classifier | Rank | Pooled F1 | Pooled precision | Pooled accuracy | Fold F1 ± SE |
|---|---|---|---|---|---|
| XGBoost | Family | 0.91 | 0.91 | 0.91 | 0.90 ± 0.019 |
| XGBoost | Genus | 0.89 | 0.89 | 0.89 | 0.88 ± 0.046 |
| XGBoost | Species | 0.88 | 0.89 | 0.88 | 0.87 ± 0.038 |
| Elastic net | Family | 0.95 | 0.95 | 0.95 | 0.95 ± 0.033 |
| Elastic net | Genus | 0.96 | 0.96 | 0.96 | 0.96 ± 0.018 |
| Elastic net | Species | 0.97 | 0.97 | 0.97 | 0.97 ± 0.014 |
| ABMIL | Family | 0.87 | 0.87 | 0.87 | 0.86 ± 0.041 |
| ABMIL | Genus | 0.91 | 0.92 | 0.91 | 0.91 ± 0.037 |
| ABMIL | Species | 0.82 | 0.83 | 0.83 | 0.82 ± 0.061 |

Scores use pooled out-of-fold predictions from the six BioProject-disjoint folds. Fold F1 is the mean ± descriptive SE across folds. Scores are rounded to two decimal places and SE to two significant figures.

**Supplementary Table S12 | Exact-taxid groups and candidate-pool coverage.**

| Taxon group | Taxid | Environments | Train/test reads per env. | Candidate BioSamples | Candidate BioProjects |
| --- | --- | --- | --- | --- | --- |
| Flavobacterium | 237 | Freshwater,Marine, Soil,Wastewater | 10/5 | 86 | 32 |
| Flavobacterium sp. | 239 | Freshwater,Marine, Wastewater | 10/5 | 49 | 20 |
| Pseudomonas | 286 | Freshwater,Marine, Soil,Wastewater | 35/15 | 124 | 39 |
| Bradyrhizobium | 374 | Freshwater,Soil, Wastewater | 10/5 | 72 | 28 |
| Enterobacteriaceae | 543 | Freshwater,Marine, Wastewater | 10/5 | 73 | 31 |
| Escherichia coli | 562 | Freshwater,Gut, Wastewater | 35/15 | 100 | 33 |
| Klebsiella pneumoniae | 573 | Freshwater,Gut, Wastewater | 35/15 | 78 | 24 |
| Streptomyces | 1883 | Freshwater,Marine, Soil,Wastewater | 35/15 | 123 | 37 |
| Comamonadaceae | 80864 | Freshwater,Soil, Wastewater | 10/5 | 84 | 28 |

Groups were evaluated in Figure **??**. Only reads assigned to the exact listed taxid were included; descendants were excluded. Budgets are per environment in each outer split, and candidate counts are before balancing. The combined pool contained 17,318 distinct reads from 147 BioSamples and 40 BioProjects. Group read sets did not overlap, but BioSamples and BioProjects were shared across groups.

Supplementary Fig. S1 | Core confusion matrices.

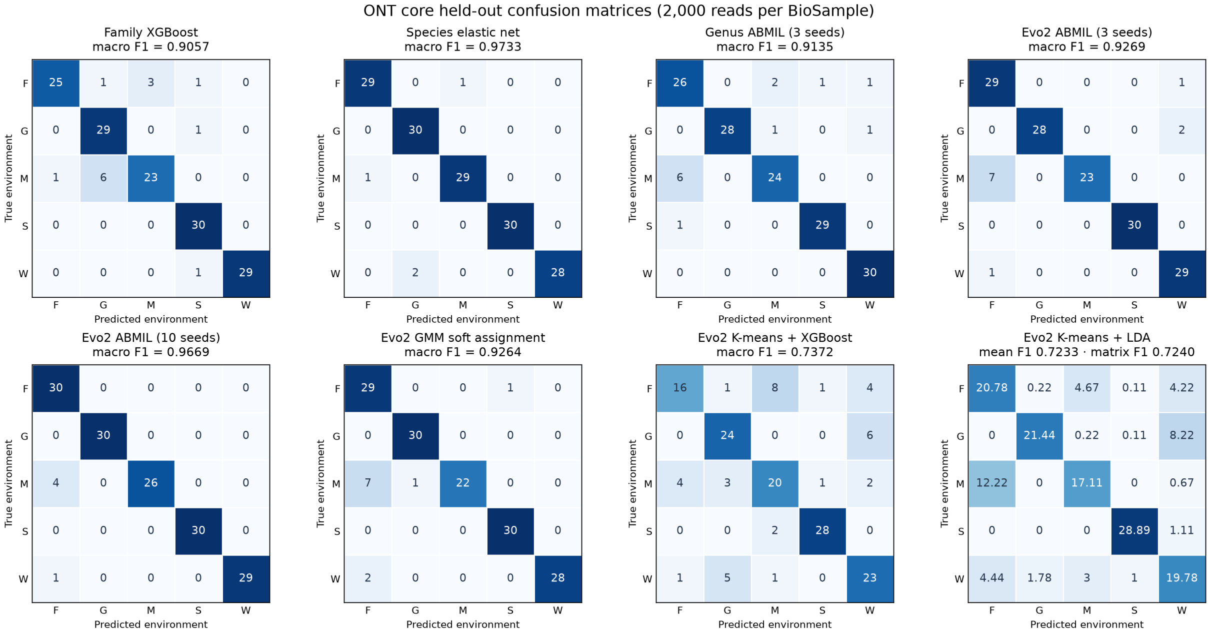



Rows are true classes and columns are predictions. F, freshwater; G, gut; M, marine; S, soil; W, wastewater. Each true-class row represents 30 BioSamples. Panel titles report pooled macro-F1, except K-means–LDA, whose mean replication score and score of the average count matrix are shown separately. The latter matrix contains mean counts over nine independently scored protocol replications.

Supplementary Fig. S2 | Read classification coverage.

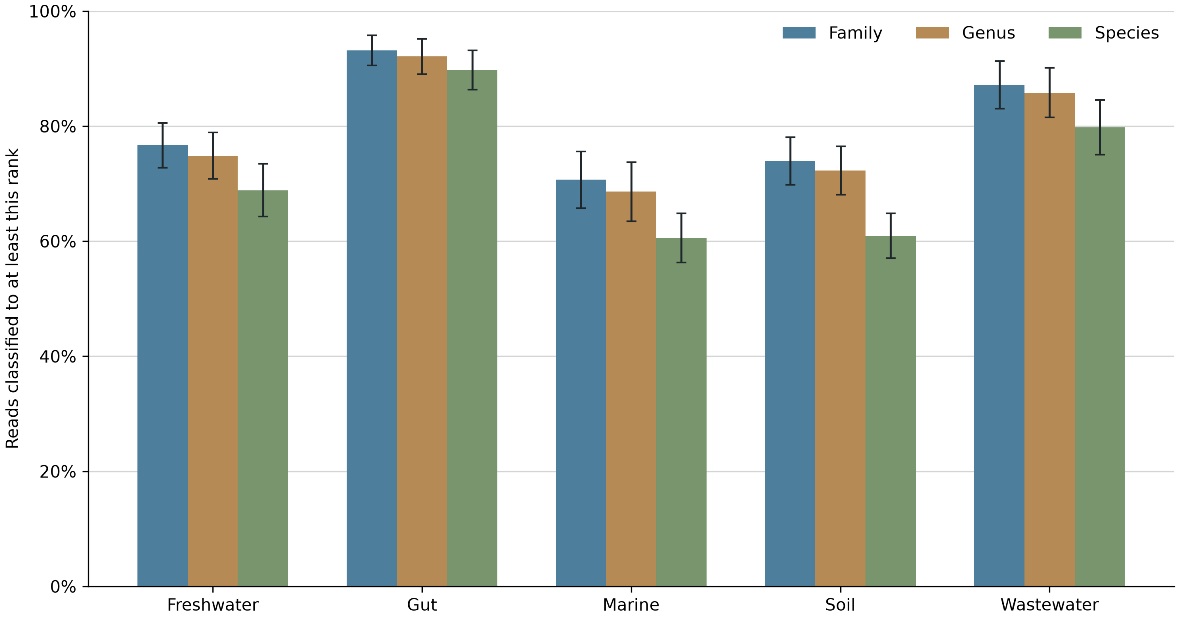


Bars show mean classified fractions at 2,000 fragments per sample, with 30 BioSamples per environment. Rank coverage includes assignments to descendant taxa. Error bars are two-sided 95% t intervals across BioSamples.

Supplementary Table S13 | PacBio panel composition and prediction.

| True class | All | Typical | Challenging |
| --- | --- | --- | --- |
| Freshwater | 5 | 0 | 5 |
| Gut | 41 | 21 | 20 |
| Marine | 40 | 19 | 21 |
| Soil | 25 | 5 | 20 |
| Wastewater | 22 | 3 | 19 |
| **Total** | **133** | **48** | **85** |

| Method | All: 5 classes | Typical: 4 classes | Challenging: 5 classes |
| --- | --- | --- | --- |
| Family XGB | 0.655090 | 1.000000 | 0.594621 |
| Species elastic net | 0.629298 | 1.000000 | 0.567610 |
| Species ABMIL | 0.640771 | 1.000000 | 0.580750 |
| Genus ABMIL | 0.683398 | 1.000000 | 0.634075 |
| GMM soft assignment | 0.685697 | 0.970516 | 0.656306 |
| ABMIL (3 seeds) | 0.704958 | 0.993243 | 0.657652 |
| ABMIL (10 seeds) | 0.699125 | 0.993243 | 0.647568 |

Scores are shown for the seven listed predictors refitted on all 150 ONT samples at 2,000 fragments per sample. Typical macro-F1 averages gut, marine, soil and wastewater while allowing all five predicted classes; All and challenging scores average all five classes. Accessions are listed in Supplementary Table S15.

Supplementary Table S14 | PacBio predictions by source project.

| Project / source | Class | n | Family XGB | Species EN | Species ABMIL | Genus ABMIL | GMM soft assignment | Evo2 ABMIL 3 |
|---|---|---|---|---|---|---|---|---|
| PRJNA1425911 | Freshwater | 5 | 0/5 (G4,S1) | 0/5 (G5) | 0/5 (S1,W4) | 0/5 (G2,W3) | 0/5 (S1,W4) | 4/5 (W1) |
| PRJEB73981 | Gut | 2 | 0/2 (M1,W1) | 2/2 | 0/2 (M2) | 0/2 (M2) | 2/2 | 0/2 (M2) |
| PRJEB52171 | Marine | 8 | 8/8 | 8/8 | 8/8 | 8/8 | 4/8 (S4) | 8/8 |
| PRJEB83306 effluent/sludge | Wastewater | 6 | 1/6 (F4,S1) | 0/6 (F3,G3) | 1/6 (F3,S2) | 5/6 (F1) | 2/6 (S4) | 0/6 (F3,S3) |
| Desert biocrust | Soil | 10 | 0/10 | 0/10 | 0/10 | 1/10 | 10/10 | 0/10 |
| PRJEB83306 influent | Wastewater | 3 | 3/3 | 3/3 | 3/3 | 3/3 | 3/3 | 3/3 |
| Acid-phase digester | Wastewater | 9 | 9/9 | 5/9 | 9/9 | 9/9 | 9/9 | 9/9 |

Entries are correct predictions/total samples. Parenthetical destinations use F, freshwater; G, gut; M, marine; S, soil; W, wastewater. The ten-seed ABMIL ensemble has the same counts as three seeds for the rows shown. Sample accessions are listed in Supplementary Table S15.

Supplementary Table S15 | PacBio sample accessions.

The typical and challenging panels span 32 and 55 source BioProjects, respectively, with two projects shared between them. Selection took one BioSample per project before additional samples from the same project. Challenging marine samples were Fram Strait seawater.

| Panel | Environment | Source BioProject | BioSample | SRA run |
| --- | --- | --- | --- | --- |
| Typical | Gut | PRJDB17221 | SAMD00154044 | DRR520503 |
| Typical | Gut | PRJDB17221 | SAMD00154081 | DRR520504 |
| Typical | Gut | PRJEB50473 | SAMEA12616356 | ERR8157883 |
| Typical | Gut | PRJEB88618 | SAMEA118767328 | ERR15289675 |
| Typical | Gut | PRJEB90666 | SAMEA118581495 | ERR15479332 |
| Typical | Gut | PRJEB90666 | SAMEA118581496 | ERR15479331 |
| Typical | Gut | PRJEB90666 | SAMEA118581497 | ERR15479329 |
| Typical | Gut | PRJNA1052403 | SAMN38817337 | SRR27281031 |
| Typical | Gut | PRJNA1052403 | SAMN38817356 | SRR27281029 |
| Typical | Gut | PRJNA1207694 | SAMN46410701 | SRR32170769 |
| Typical | Gut | PRJNA1207694 | SAMN46410702 | SRR32170768 |
| Typical | Gut | PRJNA1207694 | SAMN46410707 | SRR32170779 |
| Typical | Gut | PRJNA1445377 | SAMN56788540 | SRR37880796 |
| Typical | Gut | PRJNA1480958 | SAMN61046828 | SRR39275277 |
| Typical | Gut | PRJNA1512081 | SAMN62375819 | SRR40145764 |
| Typical | Gut | PRJNA1512081 | SAMN62375820 | SRR40145756 |
| Typical | Gut | PRJNA1512081 | SAMN62375821 | SRR40145755 |
| Typical | Gut | PRJNA754443 | SAMN20775162 | SRR15489016 |
| Typical | Gut | PRJNA754443 | SAMN20775167 | SRR15489010 |
| Typical | Gut | PRJNA798244 | SAMN25050908 | SRR17687125 |
| Typical | Gut | PRJNA893826 | SAMN31445146 | SRR22042376 |
| Typical | Marine | PRJDB11069 | SAMD00271742 | DRR267102 |
| Typical | Marine | PRJEB107967 | SAMEA6002362 | ERR16662440 |
| Typical | Marine | PRJEB52999 | SAMEA14431081 | ERR9769276 |
| Typical | Marine | PRJEB71397 | SAMEA115359318 | ERR12716959 |
| Typical | Marine | PRJEB71397 | SAMEA115359321 | ERR12716960 |
| Typical | Marine | PRJNA1088973 | SAMN40517306 | SRR28395889 |
| Typical | Marine | PRJNA1201851 | SAMN45945053 | SRR31805821 |
| Typical | Marine | PRJNA1220790 | SAMN46724718 | SRR32280818 |
| Typical | Marine | PRJNA1220791 | SAMN46724802 | SRR32280804 |
| Typical | Marine | PRJNA1220797 | SAMN46724772 | SRR32280803 |
| Typical | Marine | PRJNA1220803 | SAMN46724779 | SRR32280806 |
| Typical | Marine | PRJNA1220805 | SAMN46724738 | SRR32280801 |
| Typical | Marine | PRJNA1220921 | SAMN46724638 | SRR32280797 |
| Typical | Marine | PRJNA1220941 | SAMN46725100 | SRR32280805 |
| Typical | Marine | PRJNA1220977 | SAMN46724652 | SRR32280800 |

| Panel | Environment | Source BioProject | BioSample | SRA run |
| --- | --- | --- | --- | --- |
| Typical | Marine | PRJNA1263017 | SAMN48507310 | SRR33572886 |
| Typical | Marine | PRJNA1275043 | SAMN49011031 | SRR34002084 |
| Typical | Marine | PRJNA853328 | SAMN29384517 | SRR19888800 |
| Typical | Marine | PRJNA853328 | SAMN29384519 | SRR19888798 |
| Typical | Soil | PRJEB108436 | SAMEA122182859 | ERR17228980 |
| Typical | Soil | PRJEB108436 | SAMEA122182860 | ERR17228981 |
| Typical | Soil | PRJEB108436 | SAMEA122182863 | ERR17228984 |
| Typical | Soil | PRJEB88618 | SAMEA118770165 | ERR15289804 |
| Typical | Soil | PRJEB97182 | SAMEA120139550 | ERR15660930 |
| Typical | Wastewater | PRJEB83306 | SAMEA117491905 | ERR14064710 |
| Typical | Wastewater | PRJEB83306 | SAMEA117491906 | ERR14064711 |
| Typical | Wastewater | PRJEB83306 | SAMEA117491907 | ERR14064712 |
| Challenging | Freshwater | PRJNA1425911 | SAMN55638432 | SRR37290268 |
| Challenging | Freshwater | PRJNA1425911 | SAMN55638433 | SRR37290267 |
| Challenging | Freshwater | PRJNA1425911 | SAMN55638434 | SRR37290266 |
| Challenging | Freshwater | PRJNA1425911 | SAMN55638435 | SRR37290265 |
| Challenging | Freshwater | PRJNA1425911 | SAMN55638436 | SRR37290264 |
| Challenging | Gut | PRJDB39835 | SAMD01783039 | DRR844390 |
| Challenging | Gut | PRJDB39835 | SAMD01783047 | DRR844398 |
| Challenging | Gut | PRJEB60080 | SAMEA113935626 | ERR12087271 |
| Challenging | Gut | PRJEB65885 | SAMEA114332041 | ERR12034916 |
| Challenging | Gut | PRJEB73981 | SAMEA115428378 | ERR12772242 |
| Challenging | Gut | PRJEB73981 | SAMEA115428379 | ERR12772237 |
| Challenging | Gut | PRJNA1073587 | SAMN39834442 | SRR27902278 |
| Challenging | Gut | PRJNA1073587 | SAMN39834443 | SRR27902277 |
| Challenging | Gut | PRJNA1314805 | SAMN51168102 | SRR35275446 |
| Challenging | Gut | PRJNA1340093 | SAMN52639898 | SRR35949448 |
| Challenging | Gut | PRJNA1340468 | SAMN52640521 | SRR35949446 |
| Challenging | Gut | PRJNA1340529 | SAMN52639294 | SRR35949624 |
| Challenging | Gut | PRJNA1343562 | SAMN52640355 | SRR35949447 |
| Challenging | Gut | PRJNA1343929 | SAMN52638350 | SRR35949619 |
| Challenging | Gut | PRJNA1343987 | SAMN52639453 | SRR35949622 |
| Challenging | Gut | PRJNA1425444 | SAMN55414495 | SRR37275304 |
| Challenging | Gut | PRJNA1445377 | SAMN56788538 | SRR37880802 |
| Challenging | Gut | PRJNA1445377 | SAMN56788539 | SRR37880799 |
| Challenging | Gut | PRJNA595610 | SAMN13561983 | SRR10963010 |
| Challenging | Gut | PRJNA748109 | SAMN29146368 | SRR19683891 |
| Challenging | Marine | PRJEB41592 | SAMEA7670921 | ERR4920901 |
| Challenging | Marine | PRJEB41592 | SAMEA7670922 | ERR4920902 |
| Challenging | Marine | PRJEB41592 | SAMEA7670923 | ERR4920903 |
| Challenging | Marine | PRJEB52171 | SAMEA14026315 | ERR9575726 |

| Panel | Environment | Source BioProject | BioSample | SRA run |
|---|---|---|---|---|
| Challenging | Marine | PRJEB52171 | SAMEA14026317 | ERR9575724 |
| Challenging | Marine | PRJEB52171 | SAMEA14026318 | ERR9575723 |
| Challenging | Marine | PRJEB52171 | SAMEA14026319 | ERR9575722 |
| Challenging | Marine | PRJEB52171 | SAMEA14026320 | ERR9575721 |
| Challenging | Marine | PRJEB52171 | SAMEA14026321 | ERR9575720 |
| Challenging | Marine | PRJEB52171 | SAMEA14026322 | ERR9575719 |
| Challenging | Marine | PRJEB52171 | SAMEA14026323 | ERR9575718 |
| Challenging | Marine | PRJEB58071 | SAMEA112246013 | ERR10946520 |
| Challenging | Marine | PRJEB66156 | SAMEA114493751 | ERR12120029 |
| Challenging | Marine | PRJEB67368 | SAMEA114492587 | ERR12117673 |
| Challenging | Marine | PRJEB67368 | SAMEA114492588 | ERR12117674 |
| Challenging | Marine | PRJEB67368 | SAMEA114492595 | ERR12117681 |
| Challenging | Marine | PRJEB67368 | SAMEA114492597 | ERR12117683 |
| Challenging | Marine | PRJEB67368 | SAMEA114492598 | ERR12117684 |
| Challenging | Marine | PRJEB67368 | SAMEA114492620 | ERR12117706 |
| Challenging | Marine | PRJEB67368 | SAMEA114492626 | ERR12117712 |
| Challenging | Marine | PRJEB67368 | SAMEA114492631 | ERR12117717 |
| Challenging | Soil | PRJNA1126331 | SAMN41942390 | SRR29483437 |
| Challenging | Soil | PRJNA1126331 | SAMN41942391 | SRR29483436 |
| Challenging | Soil | PRJNA1148538 | SAMN43207372 | SRR30280131 |
| Challenging | Soil | PRJNA1148567 | SAMN43207250 | SRR30280143 |
| Challenging | Soil | PRJNA1148568 | SAMN43207205 | SRR30280145 |
| Challenging | Soil | PRJNA1148570 | SAMN43207072 | SRR30280117 |
| Challenging | Soil | PRJNA1148584 | SAMN43207294 | SRR30280140 |
| Challenging | Soil | PRJNA1148591 | SAMN43207251 | SRR30280138 |
| Challenging | Soil | PRJNA1148637 | SAMN43208126 | SRR30280120 |
| Challenging | Soil | PRJNA1324587 | SAMN51270146 | SRR35809332 |
| Challenging | Soil | PRJNA1324596 | SAMN51270152 | SRR35809155 |
| Challenging | Soil | PRJNA1324599 | SAMN51269028 | SRR35808553 |
| Challenging | Soil | PRJNA1324603 | SAMN51270801 | SRR35808779 |
| Challenging | Soil | PRJNA1324654 | SAMN51270005 | SRR35812310 |
| Challenging | Soil | PRJNA1324702 | SAMN51269029 | SRR35808900 |
| Challenging | Soil | PRJNA1324703 | SAMN51270145 | SRR35809336 |
| Challenging | Soil | PRJNA1324922 | SAMN51270149 | SRR35808611 |
| Challenging | Soil | PRJNA1324923 | SAMN51270148 | SRR35808621 |
| Challenging | Soil | PRJNA1325016 | SAMN51271163 | SRR35808874 |
| Challenging | Soil | PRJNA1456484 | SAMN57408499 | SRR38223762 |
| Challenging | Wastewater | PRJEB48021 | SAMEA9994818 | ERR7015089 |
| Challenging | Wastewater | PRJEB83306 | SAMEA117491908 | ERR14064713 |
| Challenging | Wastewater | PRJEB83306 | SAMEA117491909 | ERR14064714 |
| Challenging | Wastewater | PRJEB83306 | SAMEA117491910 | ERR14064715 |

| Panel | Environment | Source BioProject | BioSample | SRA run |
|---|---|---|---|---|
| Challenging | Wastewater | PRJEB83306 | SAMEA117491911 | ERR14064716 |
| Challenging | Wastewater | PRJEB83306 | SAMEA117491912 | ERR14064717 |
| Challenging | Wastewater | PRJEB83306 | SAMEA117491913 | ERR14064718 |
| Challenging | Wastewater | PRJNA1029205 | SAMN37864935 | SRR26425191 |
| Challenging | Wastewater | PRJNA1029214 | SAMN37864934 | SRR26425197 |
| Challenging | Wastewater | PRJNA1029224 | SAMN37864949 | SRR26424594 |
| Challenging | Wastewater | PRJNA1029226 | SAMN37864941 | SRR26424695 |
| Challenging | Wastewater | PRJNA1029228 | SAMN37864944 | SRR26424702 |
| Challenging | Wastewater | PRJNA1029229 | SAMN37864953 | SRR26424706 |
| Challenging | Wastewater | PRJNA1029230 | SAMN37864921 | SRR26424703 |
| Challenging | Wastewater | PRJNA1029233 | SAMN37864919 | SRR26424708 |
| Challenging | Wastewater | PRJNA1339901 | SAMN52638230 | SRR35984808 |
| Challenging | Wastewater | PRJNA1340259 | SAMN52637742 | SRR35985047 |
| Challenging | Wastewater | PRJNA768576 | SAMN22064502 | SRR19542532 |
| Challenging | Wastewater | PRJNA768577 | SAMN22064467 | SRR19542534 |

**Supplementary Table S16 | Taxonomy ABMIL after depth-matched training.**

| Fragments | Genus F1 | Genus SD | Species F1 | Species SD |
| --- | --- | --- | --- | --- |
| 5 | 0.51 | 0.017 | 0.38 | 0.028 |
| 10 | 0.61 | 0.025 | 0.46 | 0.020 |
| 20 | 0.68 | 0.026 | 0.53 | 0.015 |
| 50 | 0.76 | 0.014 | 0.66 | 0.031 |
| 100 | 0.80 | 0.015 | 0.75 | 0.030 |
| 300 | 0.85 | 0.028 | 0.83 | 0.017 |
| 500 | 0.85 | 0.018 | 0.82 | 0.021 |
| 1000 | 0.88 | 0.021 | 0.86 | 0.022 |
| 1500 | 0.87 | 0.033 | 0.88 | 0.025 |
| 2000 | 0.91 | 0.00 | 0.82 | 0.00 |

Means and SD summarize ten trained-model means, each averaged over ten matched-depth held-out subsets. The 2,000-fragment endpoint uses the unique full-depth input once, so its SD is zero.

**Supplementary Table S17 | Paired comparisons at five fragments in the typical PacBio panel.**

| Comparator | $\Delta$macro-F1 | Paired 95% CI |
| --- | ---: | ---: |
| Genus ABMIL | +0.0797 | [0.0459, 0.1164] |
| Family XGBoost | +0.1494 | [0.1101, 0.1950] |
| Species elastic net | +0.5323 | [0.4879, 0.5810] |
| Evo2 GMM soft assignment | +0.2351 | [0.2045, 0.2776] |

Differences are Evo2 ABMIL minus the comparator for models trained on ONT and tested on PacBio at five fragments. Intervals are pointwise paired 95% BioProject-cluster bootstrap intervals (5,000 draws). All four contrasts remained positive under simultaneous 95% bands for this four-comparison family (S3.3).

**Supplementary Table S18 | Paired comparisons against genus ABMIL in the challenging PacBio panel.**

| Fragments | Evo2 ABMIL − Genus ABMIL<br>Δmacro-F1 [paired 95% CI] | Evo2 GMM soft assignment − Genus ABMIL<br>Δmacro-F1 [paired 95% CI] |
|---:|:---:|:---:|
| 5 | +0.1273 [0.0841, 0.1641] | −0.0204 [−0.0598, 0.0171] |
| 10 | +0.1328 [0.0864, 0.1761] | −0.0265 [−0.0836, 0.0360] |
| 20 | +0.1030 [0.0554, 0.1543] | +0.0548 [0.0013, 0.1089] |
| 50 | +0.1003 [0.0507, 0.1519] | +0.0967 [0.0654, 0.1389] |
| 100 | +0.0717 [0.0093, 0.1334] | +0.0610 [0.0249, 0.1088] |
| 300 | +0.0188 [−0.0256, 0.0700] | +0.0541 [0.0015, 0.1200] |
| 500 | +0.0161 [−0.0396, 0.0785] | +0.0381 [−0.0189, 0.1100] |
| 1,000 | +0.0306 [−0.0135, 0.0806] | +0.0500 [−0.0084, 0.1210] |
| 1,500 | +0.0181 [−0.0416, 0.0826] | +0.0490 [−0.0112, 0.1200] |
| 2,000 | +0.0730 [0.0302, 0.1166] | +0.0666 [−0.0045, 0.1408] |

Genus ABMIL was the strongest taxonomic predictor at every evaluated depth. Positive differences favor the Evo2 method; intervals are pointwise paired 95% BioProject-cluster bootstrap intervals (5,000 draws). Simultaneous bands covered 60 contrasts: two Evo2 methods versus three taxonomic predictors at ten depths. Evo2 ABMIL retained advantages over all three taxonomic predictors at 5, 10, 20 and 50 fragments; GMM soft assignment did not retain an advantage over all three at any depth (S3.3).
